# Calcium-activated protein secretion for controlled delivery with synthetic cells

**DOI:** 10.64898/2026.12.10.773038

**Authors:** Samuel J. Chen, Parsa Parvizian, Alexander J. Huang, Allen P. Liu

## Abstract

Synthetic cells are nonliving structures that mimic biological cells and hold promise for stimuli-responsive drug delivery. A key design challenge is coupling different sensing systems to a robust release mechanism. Here, we introduce calcium-activated protein secretion (CAPS), a system that releases purified, preloaded protein and peptide cargo from synthetic cells via a calcium-activated protease. Inspired by calcium’s role as a second messenger in living cells, we chose it as a trigger to link upstream sensing modules, such as gated ion channels or pores, to cargo release. Cargo fused to the cell-penetrating peptide penetratin is tethered to lipid membranes through His_6_–Ni-NTA or SNAP-tag–benzylguanine interactions. Calcium activates calpain-1, which cleaves the cargo from its membrane tether, allowing penetratin to mediate its passage across the synthetic cell membrane. We demonstrate calpain-mediated cleavage using supported lipid bilayers with excess membrane reservoir (SUPER) templates. In synthetic cells, calcium influx mediated by a calcium ionophore triggered redistribution of CAPS-mCherry from the membrane to the lumen. We further demonstrate extracellular release of a mCherry-FLAG-tag protein and HiBiT peptide. This platform provides a useful tool for future integration with sensing systems to develop synthetic cells for programmable, stimuli-responsive therapeutics.

## Introduction

Synthetic cells are nonliving, cell-like structures engineered from the bottom up to recapitulate selected cellular functions. In recent years, they have been developed to respond to mechanical ^1–3^, chemical ^4–6^, and physical cues such as light ^7–9^, to compute complex responses through genetic logic gates and regulatory cascades ^2,10–12^, and to release diverse cargo ^4,10,13,14^. They have demonstrated potential in applications ranging from reconstituted minimal systems for studying molecular cell biology ^15–17^ to biosensors for environmental sensing ^5,6^. However, one particularly promising application is stimuli-responsive drug delivery. Synthetic cells can potentially integrate multiple sensing systems to generate dose-dependent outputs following local signal processing ^5,11,18^. This capability could fill an underserved middle ground between targeted nanoparticles and engineered living cell therapies. Their nonliving, bottom-up architecture offers a route to programmable stimuli-responsive delivery, with potential benefits in cost and scalability relative to engineered living cell therapies and advantages in response complexity relative to conventional targeted drug delivery platforms.

To date, therapeutic applications of synthetic cells include glucose-responsive insulin delivery in diabetic mice ^14^, cell-free expression of the cytotoxin *Pseudomonas* exotoxin A in murine breast tumors ^19^, release of brain-derived neurotrophic factor to promote neuronal differentiation *in vitro* ^10^, and production of basic fibroblast growth factor to stimulate angiogenesis in implanted matrices ^20^. These systems employ delivery mechanisms tailored to their respective applications, which, although well suited to these demonstrations, may limit adaptability to other applications. In particular, these mechanisms have either limited controllability (e.g., cell-free protein expression begins immediately after administration ^19,20^) or limited adaptability to other sensing modules (e.g., insulin secretion is triggered only by a decrease in pH, and signal transduction requires pumping protons into the synthetic cell ^14^). Adapting such sensor–release architectures to different inputs may require significant redesign. These examples motivate a complementary secretion module that couples cargo release to a common intracellular signal while maintaining a simple design through the use of purified, preloaded cargo. Such a module could support a future in which simple, yet robust sensor and release modules can be readily mixed and matched to design complex synthetic cell systems that are easy to implement.

Inspired by biological signaling, we chose calcium ions, a common second messenger, to connect our proposed response system to upstream sensing modules ^21^. Calcium influx into synthetic cells can be triggered through ion channels or gated pores that permit the passage of ions or small molecules. Examples already demonstrated to mediate calcium entry into synthetic cells include the mechanosensitive channel of large conductance (MscL) ^1^ and the contact-dependent unblocking of α-hemolysin pores in a synthetic predator–prey system ^22^.

We focused on purified proteins and peptides as cargo. Although small molecules can be more readily released through membrane pores or passive diffusion, proteins and peptides enable therapeutic functions that are difficult to reproduce with small molecules. They also provide access to the molecular toolkit used by living cells, including cytokines ^23^, chemokines ^24^, antibodies ^23^, and hormones ^14^. Furthermore, protein therapeutics can be challenging to deliver without protection ^25^ and require control over delivery location and timing to maximize efficacy and minimize off-target effects ^23,26^. These properties make them suitable candidates for delivery from synthetic cells. Although cell-free protein expression is an attractive strategy for synthetic cell-based protein delivery, the complexity of the expression machinery, relatively low yields within synthetic cells, and limitations in producing complex proteins motivated our use of purified protein and peptide cargo.

Here, we introduce the calcium-activated protein secretion (CAPS) system, a secretion platform that releases protein or peptide cargo in response to calcium influx into synthetic cells (**Figure 1**). Inspired by the previously developed Tobacco Etch Virus (TEV) protease-mediated releasable actin-binding protein (TRAP) secretion system ^7^, CAPS fuses purified protein or peptide cargo to a cell-penetrating peptide (CPP) to facilitate cargo translocation across the membrane. We used penetratin, a 16-amino-acid CPP derived from the *Drosophila* Antennapedia homeodomain, based on its previous use in synthetic cells ^6,7,13^. Unlike the TRAP system, the cargo–CPP fusion is initially immobilized at the inner surface of the synthetic cell membrane through either noncovalent interactions between a His_6_ tag and Ni-NTA-functionalized lipids or covalent bonding between a SNAP-tag and benzylguanine (BG)-functionalized lipids ^27^. Immobilizing the cargo near the inner leaflet takes advantage of the existing vesicle membrane as a substrate and minimizes the distance the cargo must travel to reach the bilayer for release. These two immobilization strategies also demonstrate the flexibility of the system: His_6_ tags are widely used for protein purification, allowing immobilization without significantly increasing the size of the cargo construct, whereas SNAP-tags provide specificity and stronger attachment. Cargo release is mediated by the calcium-sensitive protease calpain-1. In CAPS constructs, a cleavage domain containing the engineered calpain cleavage sequence EPLFAERK ^28^ lies between the cargo–CPP fusion and the immobilization domain (His_6_ tag and/or SNAP-tag). Flexible linkers flank the cleavage sequence to improve its accessibility to calpain-1. Following calcium influx, calpain-1 is activated and cleaves the cargo from its membrane tether, allowing CPP-mediated translocation across the synthetic cell membrane into the extracellular space. We validate CAPS stepwise, first testing calpain-mediated cleavage on supported lipid bilayers with excess membrane reservoir (SUPER) templates ^29^, then demonstrating the complete system in synthetic cells with the calcium ionophore A23187 mediating calcium influx.

**Figure 1.**
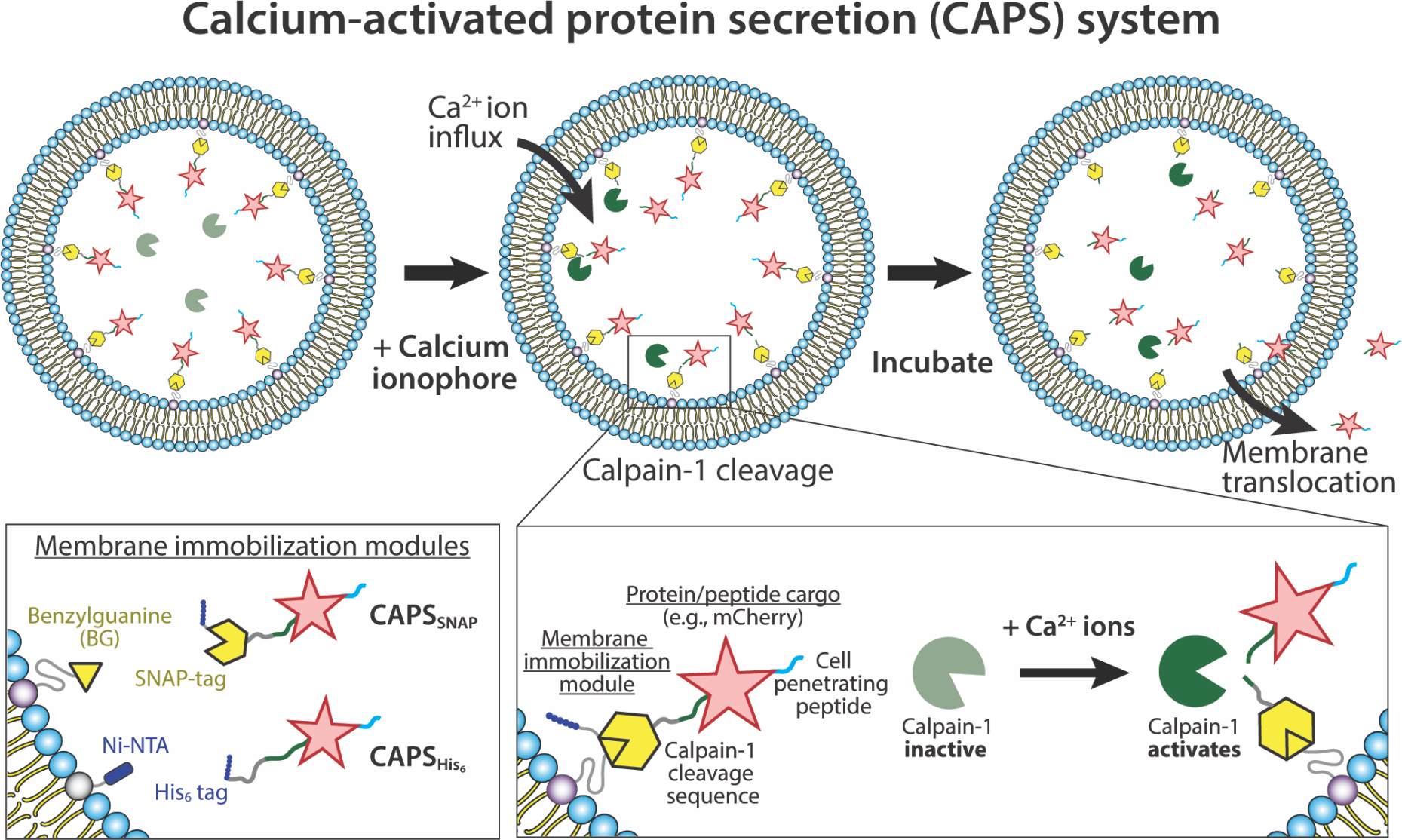
Schematic of the calcium-activated protein secretion (CAPS) system. Calcium influx into synthetic cells activates the calcium-sensitive protease calpain-1, which cleaves CAPS constructs to release cargo from the synthetic cell membrane. The cell-penetrating peptide fused to the cargo subsequently mediates its translocation across the membrane into the extracellular space. CAPS constructs contain four key components: a membrane immobilization module that anchors the cargo to the synthetic cell membrane via His_6_–Ni-NTA or SNAP-tag–benzylguanine (BG) interactions, the protein or peptide cargo, a calpain-1 cleavage sequence, and the cell-penetrating peptide penetratin.

## Results

### Development and validation of CAPS on supported lipid bilayers with excess membrane reservoir (SUPER) templates

To validate CAPS before encapsulation in synthetic cells, we purified different CAPS variants and immobilized them on SUPER template membranes (**Figure 2A, Figure S1**). The membranes consisted primarily of DOPC and cholesterol and contained either 5% DGS-Ni-NTA for His_6_-mediated immobilization or 1% DOPE-BG for SNAP-tag-mediated immobilization. Unless otherwise stated, we used mCherry as the model cargo in all CAPS constructs throughout this study (**Figure 2A**). Each variant bound only to SUPER templates containing a functionalized lipid specific to its membrane immobilization module. No nonspecific binding to SUPER template membranes was observed (**Figure S2**).

**Figure 2.**
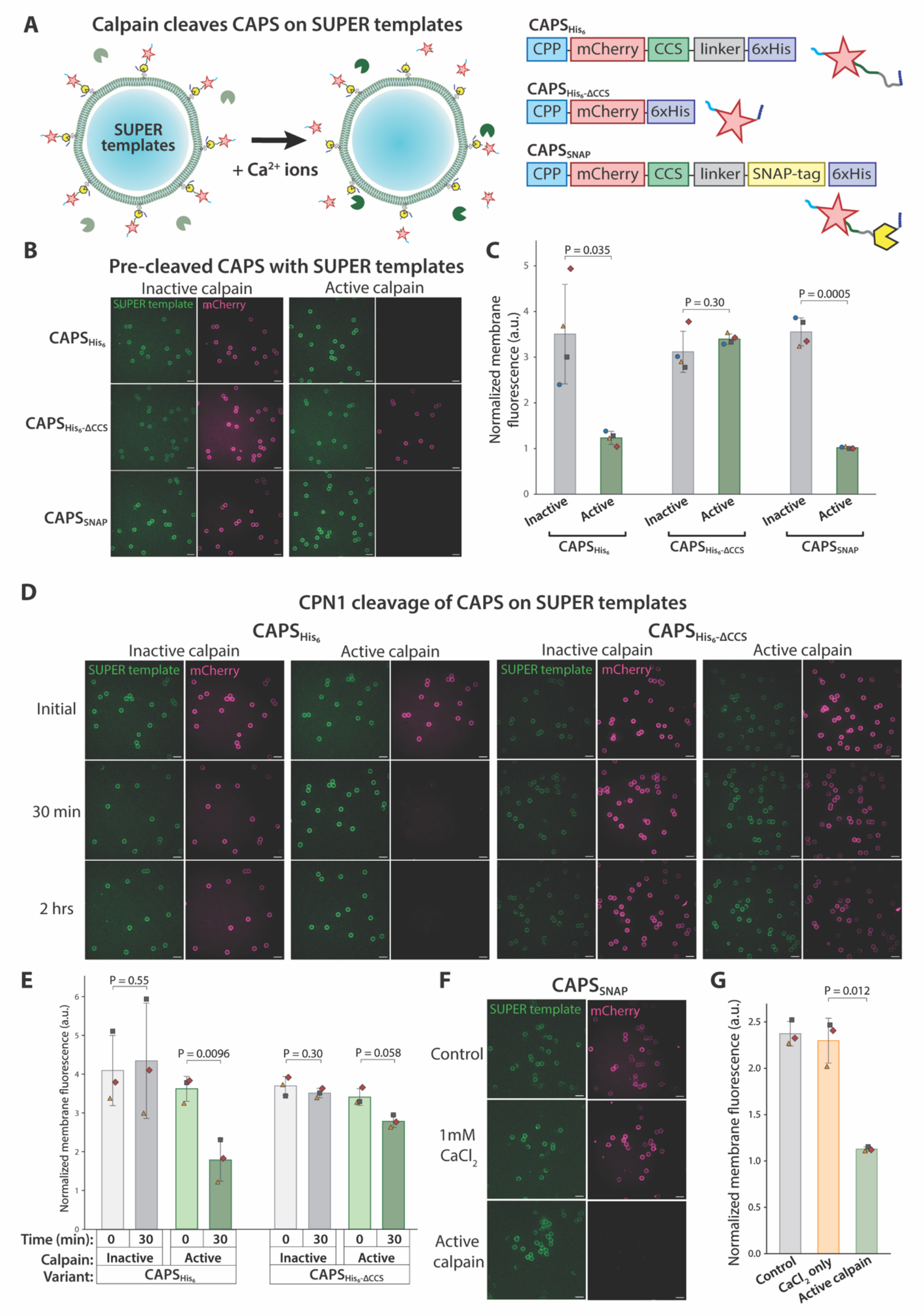
Calpain-1-mediated release of membrane-tethered mCherry cargo from SUPER templates. **(A)** Schematic of calpain-1-mediated cleavage of mCherry-containing CAPS constructs on SUPER templates and of the constructs used in this figure. **(B)** Confocal images of SUPER templates following incubation with CAPS constructs that were pretreated with inactive (225 nM calpain-1) or active calpain-1 (1 mM CaCl_2_ + 225 nM calpain-1) in bulk. **(C)** Quantification of mCherry fluorescence on SUPER template membranes normalized to the local background surrounding each template for each condition in (B) (*n* ≥ 195 SUPER templates per condition across four independent replicates). **(D)** Representative confocal images of SUPER templates functionalized with CAPS_His6_ or CAPS_His6-ΔCCS_ before and after 30 min or 2 h of incubation with inactive or active calpain-1. **(E)** Comparison of normalized membrane fluorescence on SUPER templates functionalized with CAPS_His6_ or CAPS_His6-ΔCCS_ and incubated with inactive or active calpain-1 (*n* = 165–301 SUPER templates per condition across three independent replicates). **(F)** Confocal fluorescence images of SUPER templates functionalized with CAPS_SNAP_ after 1 h of incubation with 1 mM CaCl_2_ alone, active calpain-1 (1 mM CaCl_2_ + calpain-1), or neither reagent (control). **(G)** Normalized membrane fluorescence on CAPS_SNAP_-functionalized SUPER templates after 1 h of incubation for conditions in (F) (*n* = 98–152 SUPER templates per condition across three independent replicates). All scale bars, 10 μm.

We first tested whether CAPS variants could be cleaved at the calpain cleavage sequence in bulk. We have previously demonstrated cleavage via the same calpain cleavage sequence by purified calpain-1 in bulk using an EDANS-DABCYL FRET-pair sensor ^30^. After cleavage in bulk, we added functionalized SUPER templates to determine whether the membrane-bound species were cleaved CAPS fragments lacking mCherry or intact CAPS proteins containing mCherry. For the complete variants, CAPS_His6_ and CAPS_SNAP_, cleavage was observed only when calpain was active in the presence of calcium (**Figure 2B & 2C**). In contrast, active calpain did not release mCherry from CAPS_His6-ΔCCS_, the variant lacking the calpain cleavage sequence; the intact variant, including mCherry, remained immobilized on the SUPER templates (**Figure 2B & 2C**).

After establishing cleavage in bulk, we tested cleavage of membrane-immobilized CAPS. Ni-NTA-functionalized SUPER templates decorated with CAPS_His6_ or CAPS_His6-ΔCCS_ were incubated with inactive calpain (i.e., calpain without calcium) or active calpain (i.e., calpain supplemented with 1 mM CaCl_2_). mCherry fluorescence was measured immediately before incubation (initial) and after 30 min and 2 h. With active calpain, CAPS_His6_ showed a pronounced decrease in membrane fluorescence after 30 min, whereas fluorescence in the CAPS_His6-ΔCCS_ condition remained largely unchanged (**Figure 2D & 2E**). The same trend persisted after 2 h (**Figure 2E**). Neither construct showed a decrease in membrane-associated mCherry fluorescence with inactive calpain. We next tested CAPS_SNAP_ on BG-functionalized SUPER templates. After 1 h, mCherry was released from the membrane only in the presence of active calpain (**Figure 2F & 2G**). Calcium alone did not induce mCherry release (**Figure 2F & 2G**). Together, these results demonstrate that membrane-immobilized CAPS constructs can be cleaved by calcium-activated calpain, validating the calcium-dependent activation of CAPS.

### Calpain cleavage of CAPS in synthetic cells triggered by calcium ionophore A23187

After establishing calpain-mediated cleavage on SUPER templates, we tested CAPS in synthetic cells (**Figure 3A**). We used the calcium ionophore A23187 to promote robust calcium influx, as verified with encapsulated, purified R-GECO1.2, a genetically encoded calcium indicator ^31^ (**Figure S3**). CAPS_SNAP_ was selected for these studies because SNAP-tag forms a covalent linkage with BG. We found that direct encapsulation of CAPS_SNAP_ or CAPS_His6_ in synthetic cells containing BG- or Ni-NTA-functionalized lipids, respectively, yielded few synthetic cells following preparation by continuous droplet interface crossing encapsulation (cDICE) or inverted emulsion ^32,33^. However, by first binding CAPS_SNAP_ to BG-functionalized small unilamellar vesicles (SUVs) and then encapsulating them together, we obtained consistent yields of synthetic cells with pronounced CAPS enrichment near the inner membrane boundary. Concurrently, these SUVs, labeled with NBD-PE, were consistently and strongly associated with the synthetic cell boundary. In fact, in the synthetic cell images shown in Figure 4, the clearly labeled synthetic cell boundaries are marked with NBD-PE incorporated into SUV membranes. The mechanism of SUV and CAPS enrichment on the synthetic cell membrane is unknown. Nevertheless, the consistent boundary enrichment observed across all experiments supports this approach as an effective means of positioning lipid-membrane-associated CAPS_SNAP_ near the inner surface of synthetic cells through SNAP-tag–BG binding. Accordingly, the CAPS system was assembled by co-encapsulating inactive calpain, EGTA to limit background calpain activation, as well as CAPS_SNAP_ and BG-functionalized SUVs.

**Figure 3.**
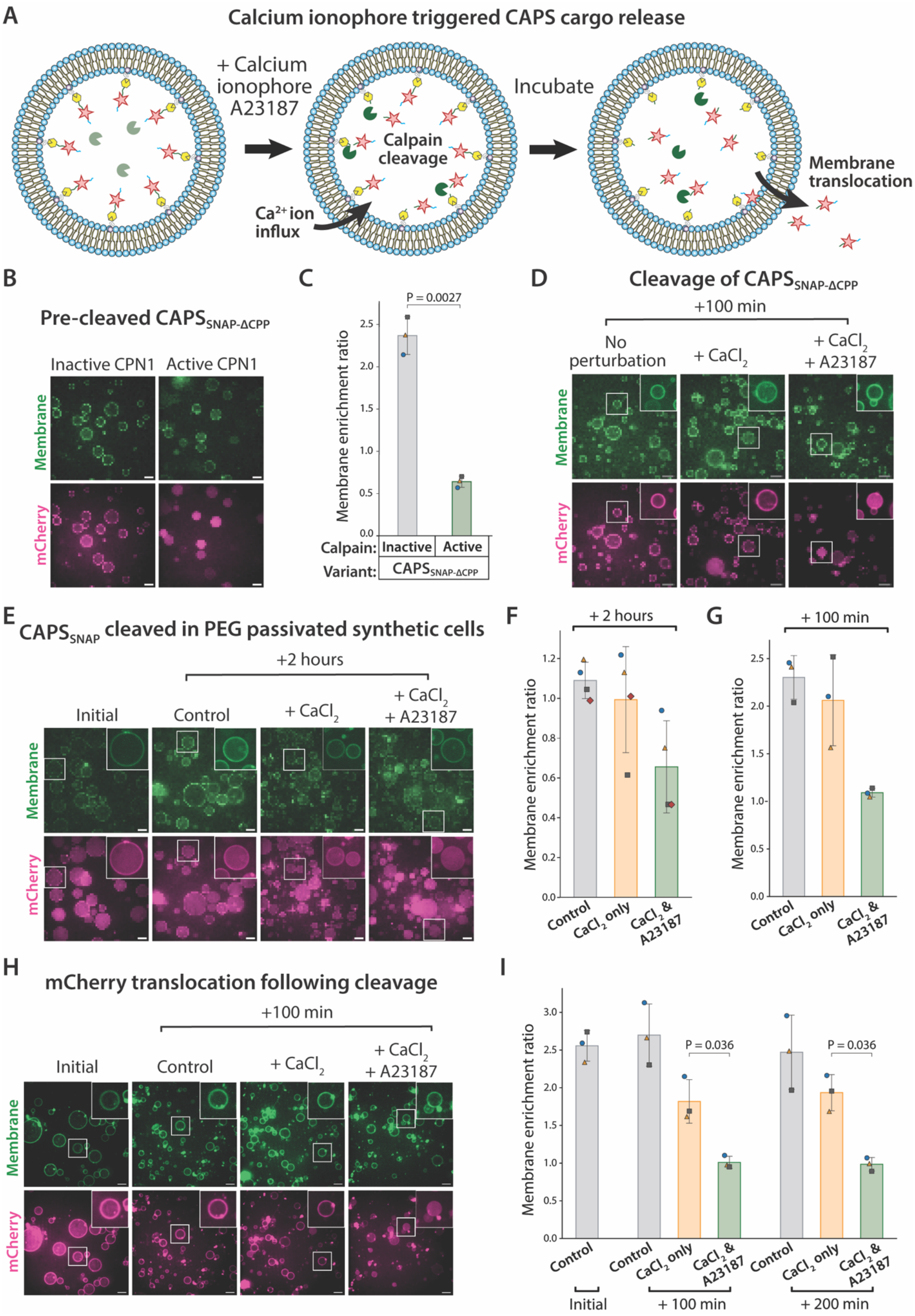
A23187-mediated calcium influx triggers calpain-1 cleavage and membrane-to-lumen redistribution of initially membrane-immobilized mCherry cargo. (A) Schematic of calcium influx induced by the calcium ionophore A23187, triggering CAPS cargo cleavage and subsequent release. (B) Representative confocal images of synthetic cells encapsulating CAPS components that were preincubated with inactive or active calpain-1 in bulk. (C) Membrane enrichment ratios for the conditions in (B), comparing membrane and luminal fluorescence to distinguish the two localization patterns (*n* = 207–292 vesicles per condition across three independent replicates). (D) Confocal fluorescence images of synthetic cells encapsulating CAPS_SNAP-ΔCPP_, either left unperturbed (control) or incubated with calcium alone or calcium plus A23187. (E) Confocal images of synthetic cells encapsulating CAPS_SNAP_, with inner membrane surfaces passivated with membrane-conjugated PEG_2K_. (F) Mean membrane enrichment ratios for PEG-passivated synthetic cells encapsulating CAPS_SNAP_ after 2 h of incubation (*n* = 169–271 vesicles per condition across four independent replicates). (G) Mean membrane enrichment ratios for synthetic cells encapsulating CAPS_SNAP-ΔCPP_ after 100 min of incubation (*n* = 138–216 vesicles per condition across three independent replicates). (H) Representative confocal images of synthetic cells encapsulating CAPS_SNAP_ before and after 100 min of incubation with neither reagent, calcium alone, or calcium plus A23187. (I) Mean membrane enrichment ratios for synthetic cells encapsulating CAPS_SNAP_ before incubation (Initial) and after 100 or 200 min of incubation (*n* = 103–299 vesicles per condition across three independent replicates). All scale bars, 10 μm.

**Figure 4.**
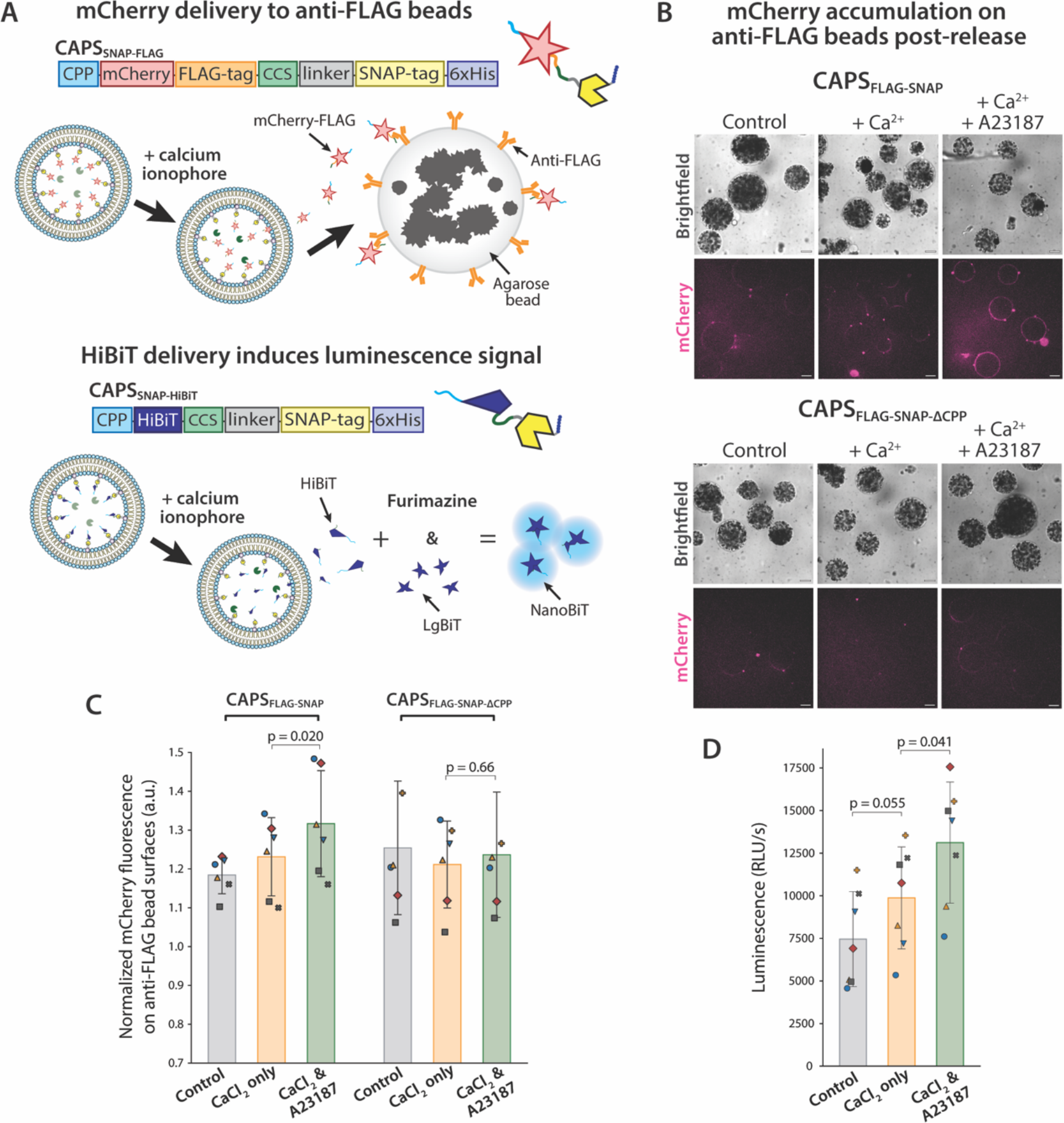
CAPS-mediated delivery of mCherry–FLAG and the HiBiT peptide. **(A)** Schematic of the CAPS delivery demonstrations for protein and peptide. (Top) mCherry fused to a FLAG-tag (mCherry–FLAG) translocates across the synthetic cell membrane following A23187-mediated calcium influx and accumulates on anti-FLAG bead surfaces. (Bottom) HiBiT released from synthetic cells binds LgBiT to reconstitute NanoBiT luciferase, which catalyzes the oxidation of furimazine, generating bioluminescence. **(B)** Representative confocal images of mCherry fluorescence on anti-FLAG beads, identified by brightfield imaging, after 17 h of incubation. (Top) Accumulation of mCherry–FLAG observed on beads surrounding synthetic cells encapsulating CAPS_SNAP-FLAG_ following incubation with calcium and A23187. (Bottom) No significant accumulation of mCherry–FLAG observed on beads surrounding synthetic cells encapsulating CAPS_SNAP-FLAG-ΔCPP_ under any of the three conditions. Scale bars, 10 μm. **(C)** Mean mCherry fluorescence at anti-FLAG bead surfaces, normalized to the local background, for all conditions shown in (B) (*n* = 81–134 beads per condition across six independent replicates). **(D)** Peak luminescence reading from the supernatants of synthetic cell populations incubated with either only CaCl_2_, CaCl_2_ plus A23187 or neither reagent (control) (*n* = 7 independent samples per condition).

To establish a benchmark for redistribution from the membrane to the lumen, we cleaved CAPS with calpain first before encapsulation. This provided a comparison between synthetic cells with CAPS_SNAP_ localized almost exclusively at the membrane and those containing fully released mCherry in the lumen. We used a truncated variant lacking CPP, CAPS_SNAP-ΔCPP_, to prevent cleaved mCherry from crossing the membrane and confounding the measurements. Membrane colocalization was quantified using the membrane enrichment ratio, defined as the ratio of background-subtracted mean membrane fluorescence to background-subtracted mean lumen fluorescence in each segmented synthetic cell. CAPS_SNAP-ΔCPP_ incubated with active calpain showed no mCherry accumulation on synthetic cell membranes, corresponding to a mean membrane enrichment ratio of 0.64. In contrast, CAPS_SNAP-ΔCPP_ incubated with inactive calpain was strongly enriched on synthetic cell membranes, with a mean ratio of 2.37 (**Figure 3B & 3C**).

Before testing the complete system, we sought to observe membrane-to-lumen redistribution of mCherry following calpain cleavage without the confounding effect of subsequent cargo export. We used two approaches. First, we tested CAPS_SNAP-ΔCPP_, which lacks CPP-mediated membrane translocation capability. Second, we tested full-length CAPS_SNAP_ in synthetic cells whose inner membrane surface was passivated with membrane-bound PEG_2K_ to prevent CPP–membrane interactions. In both configurations, A23187-triggered calcium influx activated calpain and induced clear redistribution of mCherry from the membrane to the lumen (**Figure 3D & 3E**). No significant redistribution was observed when only calcium was present outside the synthetic cells or when neither calcium nor ionophore was present (**Figure 3B & 3C**). After 100 min, synthetic cells containing CAPS_SNAP-ΔCPP_ had a mean ratio of 1.09 following A23187 activation, compared with 2.06 for calcium alone and 2.03 for neither calcium nor ionophore (**Figure 3G**); similar trends persisted after 200 min incubation (**Figure S4**). After 2 h, PEG-passivated synthetic cells triggered with A23187 had a mean membrane enrichment ratio of 0.66, compared with 0.99 for calcium alone and 1.09 for neither calcium nor ionophore (**Figure 3F**). In both experiments, the observed membrane-to-lumen redistribution in calcium-triggered synthetic cells was consistent with the differences in membrane enrichment ratios between triggered and untriggered conditions. The difference in ratios between the two configurations can be explained by their experimental design. Specifically, PEG coating likely impairs interactions between SUVs and the synthetic cell membrane. Thus, a proportion of membrane-bound CAPS would remain on SUVs in the lumen, lowering the initial enrichment of mCherry at the synthetic cell membrane before cleavage. Nonetheless, both experiments clearly show redistribution of mCherry cargo from the membrane to the lumen following calcium influx, consistent with calpain-1-dependent cleavage inside synthetic cells.

We then assembled the complete CAPS system with CAPS_SNAP_ in synthetic cells. Clear membrane-to-lumen redistribution of mCherry was observed only following A23187-triggered calcium influx, at both 100 and 200 min (**Figure 3H; Figure S5**). Membrane enrichment ratios supported these observations: A23187-triggered synthetic cells had mean ratios of 1.01 after 100 min and 0.98 after 200 min. Untriggered synthetic cells in a calcium-containing environment had mean ratios of 1.82 and 1.93 after 100 and 200 min, respectively (**Figure 3I**). The mean ratios of unperturbed synthetic cells remained relatively constant across the measured time points: 2.56 initially, 2.70 after 100 min, and 2.47 after 200 min (**Figure 3I**). Together with the preceding experiments, these findings demonstrate effective calpain-mediated cleavage following A23187-induced calcium influx, releasing mCherry from its membrane tether. Thus, the key actuation step of CAPS was established inside synthetic cells.

### CAPS mediates protein and peptide release from synthetic cells through CPP

The final step in validating CAPS was to demonstrate delivery of protein and peptide cargo across the synthetic cell membrane following calpain cleavage. We used two cargoes: the protein mCherry and the peptide HiBiT, which reconstitutes a functional luciferase in the presence of its binding partner LgBiT ^34^ (**Figure 4A**).

To visualize released mCherry, we fused a 3×FLAG tag to its C-terminus immediately before the calpain cleavage sequence, generating CAPS_SNAP-FLAG_. Anti-FLAG agarose beads positioned near synthetic cells captured released mCherry–FLAG, allowing bead-associated fluorescence to serve as a measure of protein release (**Figure 4A**). CAPS_SNAP-FLAG_ or a truncated variant lacking CPP, CAPS_SNAP-FLAG-ΔCPP_, was encapsulated with the other CAPS components. After plating, 0.5% v/v anti-FLAG agarose beads were added to the synthetic cells. The cells were then incubated for 17 h with calcium alone, calcium plus A23187, or neither. For full-length CAPS_SNAP-FLAG_, substantial mCherry fluorescence accumulated on beads near synthetic cells exposed to calcium and A23187 (**Figure 4B**). Minimal fluorescence was observed on beads near synthetic cells exposed to calcium alone or neither calcium nor ionophore (**Figure 4B**). Quantification confirmed the visual trend: the background-normalized, mean bead-surface fluorescence was significantly higher near A23187-activated synthetic cells than near untriggered synthetic cells incubated with calcium (**Figure 4C**). In contrast, A23187 did not increase bead-associated mCherry fluorescence for synthetic cells containing CAPS_SNAP-FLAG-ΔCPP_ (**Figure 4B**); all three conditions showed similarly low mean fluorescence (**Figure 4C**). Compared with full-length CAPS_SNAP-FLAG_, these results indicate that CPP plays a key role in transporting protein cargo across the synthetic cell membrane following calpain cleavage, as designed. Together, the anti-FLAG capture experiments demonstrate calcium-triggered protein delivery by CAPS.

In the second demonstration, we tested whether synthetic cells could release a functional peptide. HiBiT is an 11-amino-acid peptide that readily binds to LgBiT to reconstitute the active luciferase NanoBiT ^34^ (**Figure 4A**). We first confirmed NanoBiT bioluminescence in bulk by incubating the purified HiBiT-containing construct, CAPS_SNAP-HiBiT_, with purified LgBiT and the substrate furimazine (**Figure S6**). We then encapsulated CAPS_SNAP-HiBiT_ and the other CAPS components in synthetic cells. After incubating the synthetic cells for 100 min with calcium alone, calcium plus A23187, or neither reagent, we collected the supernatant from each condition and mixed it with purified LgBiT and furimazine. A visible pellet remained in all conditions during supernatant collection, consistent with synthetic cells retaining sufficient OptiPrep-containing encapsulated solution allowing it to sediment. Released HiBiT bound to LgBiT to reconstitute NanoBiT, which catalyzed furimazine oxidation and produced a bioluminescent signal. We measured peak bioluminescence in each condition over 30 minutes. Supernatants from synthetic cells incubated with calcium plus A23187 produced a significantly higher peak signal than those from cells incubated with calcium alone or neither reagent (**Figure 4D**). The calcium alone case produced only a moderate increase in peak bioluminescence relative to the condition with neither reagent (**Figure 4D**). This small increase was consistent with two earlier observations under the calcium-only condition: a small fraction of R-GECO–containing synthetic cells showed calcium influx, and mCherry showed slight redistribution from the membrane to the lumen. Overall, the elevated bulk bioluminescence and the ability of released HiBiT to reconstitute NanoBiT indicate that A23187-mediated calcium influx triggered the release of HiBiT from synthetic cells into the surrounding medium.

Together, these two demonstrations validate release of both protein and peptide cargo and illustrate potential applications of delivery from cell-sized synthetic vehicles. In the anti-FLAG capture assay, accumulation of mCherry–FLAG on its target through FLAG-tag affinity may resemble situations in which released protein effectors, such as cytokines or chemokines, bind receptors on nearby living cells. In the HiBiT assay, extracellular NanoLuc reconstitution illustrates how peptide release can activate an enzyme and generate a signal detectable by bulk measurements.

## Discussion

Motivated by the need for simpler protein-release modules triggered by a common intracellular signal, we developed the calcium-activated protein secretion (CAPS) system. We validated calpain-mediated cleavage of fused mCherry cargo on SUPER templates using constructs immobilized on lipid membranes through either His_6_–Ni-NTA interactions or SNAP-tag–BG bonding and demonstrated cleavage of membrane-tethered mCherry inside synthetic cells, resulting in significant redistribution from the membrane to the lumen. We showed measurable release of both protein and peptide cargo using CAPS.

Although the CAPS system has been validated to induce calcium-triggered protein release, several mechanistic questions remain unresolved. Despite extensive investigation and its use in living and synthetic cells, penetratin’s mechanism of membrane translocation remains incompletely understood. Proposed mechanisms include interactions between arginine guanidinium groups and phospholipid phosphate headgroups ^35^, as well as the formation of membrane defects or transient pores ^36^. In our experiments, mCherry fluorescence remained visible inside synthetic cells 200 min after A23187-mediated calcium influx (**Figure S5**), indicating incomplete cargo release, although these images alone do not establish the retained fraction or identify the limiting step. In a related system releasing penetratin-tagged, cell-free-expressed sfGFP, a release efficiency of ∼15.7% was reported, based on measurements of released and vesicle-retained protein ^6^. This value provides context for CPP-mediated secretion but cannot be directly extrapolated to CAPS. Nevertheless, CAPS enabled measurable protein and peptide release despite incomplete cargo export. Exploring alternative CPPs, optimizing membrane composition, or designing CPPs *de novo* for CAPS could improve release efficiency and increase the amount of cargo delivered.

The mechanism underlying the enrichment of CAPS-associated, BG-functionalized SUVs at the inner boundary of synthetic cells also remains unresolved. The observed membrane colocalization is consistent with SUV adhesion, membrane fusion, or a combination of these processes, but cannot be distinguished by the present imaging data. Although no dedicated fusion machinery was incorporated, this alone does not exclude fusion. The BG-functionalized lipid contains a 2 kDa PEG linker between DOPE and BG, which could provide a steric barrier to membrane interactions. One possibility is that relative motion during centrifugation in both cDICE and inverted emulsion methods brings encapsulated SUVs into contact with the inner vesicle membrane, facilitating adhesion through interactions mediated by SUV lipids or conjugated CAPS proteins. Clarifying the contributions of these processes could guide optimization of CAPS localization while preserving cargo accessibility for cleavage and release.

Because A23187-mediated calcium entry was used to validate CAPS, coupling protein release to upstream sensing modules remains an important next step. We previously demonstrated calcium entry into synthetic cells through membrane reconstitution of the bacterial mechanosensitive channel MscL ^1^. Integrating MscL-mediated sensing with CAPS could therefore provide a straightforward route to mechanically responsive synthetic cells ^37,38^. Because MscL opens in response to increased membrane tension, this system could potentially respond to disease-associated mechanical changes, including elevated compressive stresses generated by growing tumors ^39^, provided these changes generate sufficient tension in the synthetic cell membrane. Beyond mechanical stimuli, CAPS could be coupled to channels that mediate Ca²⁺ influx in response to a range of external stimuli. Examples include light-gated channels activated by blue light, such as the engineered Ca²⁺ channel LOCa3 and the calcium-permeable channelrhodopsin CapChR2 ^40,41^; voltage-gated channels, such as the bacterial channel CavMr ^42^; and chemically gated channels, such as the MscL G26C mutant, which is activated by the small molecule MTSET ^43^. However, functional reconstitution of these membrane proteins in synthetic cells would first need to be demonstrated.

Beyond coupling CAPS to a single sensing module, its compatibility with other release modules, cell-free protein expression machinery, and intracellular computation strategies requires further validation. Nevertheless, its reliance on only two purified protein components, the CAPS construct and calpain, limits crosstalk with other encapsulated components. Membrane tethering of the CAPS constructs and maintaining calpain in an inactive state until calcium activation may further limit unintended interactions prior to activation, potentially improving compatibility with other systems. Integration with other purified protein secretion systems, such as TRAP ^7^, could enable synthetic cell actuators with two inputs and two outputs. In a therapeutic setting, externally applied blue light at the target site could trigger the localized release of one cargo through TRAP. CAPS could then release a second cargo in response to local stimuli reflecting the patient’s response to the initial dose, either to mitigate side effects or to provide an additional dose that improves the combined efficacy of both therapeutics. Compatibility with co-encapsulated cell-free protein expression machinery could enable the release of a transcription factor to initiate cell-free transcription-translation of DNA spatially segregated from the CAPS at the membrane. Integration with these systems will be important for developing more sophisticated synthetic cell designs needed to realize the potential of synthetic cell-based drug delivery.

Engineering systems that respond to multiple inputs, perform local computation, and selectively release multiple outputs has long been a goal of stimuli-responsive drug delivery. Such systems could support the diagnosis and treatment of diverse diseases. Realizing this potential in synthetic cells requires generalizable cargo-release modules designed to integrate with upstream sensing components. CAPS addresses this need by combining calcium–calpain signaling with membrane-proximal retention of purified, preloaded cargo, enabling calcium-triggered release without new cargo synthesis. Its integration into more complex systems could support targeted, responsive drug delivery. Beyond therapeutics, CAPS-mediated protein secretion could enable communication between synthetic cells and living cells or tissues for biosensing and control of cellular behavior or differentiation. It could also facilitate communication between distinct synthetic cell populations to support the development of bioactive materials and synthetic tissues.

## Methods

### Materials

1-Palmitoyl-2-oleoyl-glycero-3-phosphocholine (16:0-18:1 PC, POPC), 1,2-dioleoyl-sn-glycero-3-phosphocholine (18:1 (Δ9-Cis) PC, DOPC), 1,2-dioleoyl-sn-glycero-3-phosphoethanolamine-N-(7-nitro-2-1,3-benzoxadiazol-4-yl) (ammonium salt) (18:1 NBD PE, NBD-PE), 1,2-dioleoyl-sn-glycero-3-[(N-(5-amino-1-carboxypentyl)iminodiacetic acid)succinyl] (nickel salt) (18:1 DGS-NTA(Ni), Ni-NTA), and 1,2-dioleoyl-sn-glycero-3-phosphoethanolamine-N-[benzylguanine(polyethylene glycol)-2000] (18:1 PE-PEG2000-benzylguanine, DOPE-BG) were purchased from Avanti Polar Lipids (Alabaster, AL, USA). Cholesterol-functionalized PEG_2K_ was purchased from Creative PEGWorks (Chapel Hill, NC, USA). Silica beads used to prepare SUPER templates were purchased from Bangs Laboratories (Fishers, IN, USA). Thermo Scientific™ Nunc 96-well optical-bottom plates (catalog no. 165305) were purchased from Thermo Fisher Scientific Co. (Waltham, MA, USA). Furimazine was purchased from Promega (Madison, WI, USA). The site-directed mutagenesis kit was purchased from NEB (Ipswich, MA, USA). Precision Plus Protein Dual Color Standards for SDS-PAGE was purchased from BioRad (Hercules, CA, USA). SurePAGE™ Bis-Tris gels for SDS-PAGE was purchased from GenScript (Piscataway, NJ, USA). Corning® 384-well low-volume microplates, cholesterol, mineral oil (for cDICE and for inverted emulsion), silicone oil, OptiPrep™ density gradient medium, calpain-1 from porcine erythrocytes, Anti-FLAG® M2 magnetic beads, and all other chemicals were purchased from Millipore-Sigma (St. Louis, MO, USA), unless otherwise specified.

CAPS_His6_, CAPS_SNAP_, CAPS_SNAP-FLAG_, and R-GECO1.2 plasmids in pET-24(+) vectors were synthesized and cloned by Twist Bioscience (San Francisco, CA, USA). All DNA sequences can be found in **Supplementary Notes**.

### Cloning and plasmid DNA preparation

Plasmids expressing R-GECO1.2, CAPS_His6_, CAPS_SNAP_, and CAPS_SNAP-FLAG_, were generated by Twist Bioscience by cloning sequences expressing each protein into a pET-24(+) vector. Plasmids expressing CAPS_His6-ΔCCS_, CAPS_SNAP-ΔCPP_, and CAPS_SNAP-FLAG-ΔCPP_ were cloned from pET-24(+) plasmids expressing CAPS_His6_, CAPS_SNAP_, and CAPS_SNAP-FLAG_ by deleting the sequences containing either the CPP (for ΔCPP variants) or the calpain-cleavage sequence and surrounding linker sequences (ΔCCS variants) using a site-directed mutagenesis kit (NEB). The plasmid encoding CAPS_SNAP-HiBiT_ was generated from the pET-24(+) plasmid encoding CAPS_SNAP_ by replacing the mCherry coding sequence with the HiBiT coding sequence. First, PCR was used to amplify the plasmid backbone and remaining CAPS coding sequence while excluding the mCherry coding region. A second round of PCR using a different primer pair introduced the HiBiT coding sequence. The resulting linear PCR product was purified using a gel extraction kit (NEB) and circularized using the kinase–ligase–DpnI (KLD) enzyme mix supplied with the site-directed mutagenesis kit (NEB).

All cloned constructs were then transformed into XL-10 Gold cells. Five individual colonies were picked from an LB agar plate containing 50 μg/mL kanamycin. The colonies were then grown overnight in 7 mL of LB supplemented with 50 μg/mL kanamycin at 37 °C with shaking at 220 rpm. Plasmids were purified using a miniprep kit (Qiagen), and their sequences were verified by nanopore sequencing (Eurofins or Plasmidsaurus).

### Bacterial expression and protein purification

Proteins were expressed in bacteria and purified using a conventional His-tag purification protocol described elsewhere ^44^. Plasmids encoding all CAPS constructs and R-GECO1.2 were transformed into BL21 DE3-pLysS cells (Novagen). A single colony was picked from an LB agar plate and grown overnight in 10 mL of LB supplemented with 50 μg/mL kanamycin at 37 °C with shaking at 220 rpm. The next day, the culture was diluted in 1 L of LB supplemented with 50 μg/mL kanamycin and grown at 37 °C with shaking at 220 rpm. Protein expression was induced with 0.4 mM isopropyl β-D-1-thiogalactopyranoside (IPTG) when the OD_600_ reached 0.5–0.6. Following induction, the culture was incubated at 24 °C with shaking at 200 rpm for 16–20 hrs.

Cells were harvested by centrifugation at 6,000 *× g* for 25 min. The cell pellet was resuspended in 35 mL of lysis buffer containing 50 mM Tris-HCl (pH 7.4), 300 mM NaCl, 30 mM imidazole, and two tablets of cOmplete™ Mini protease inhibitor cocktail (Roche). For R-GECO1.2 purification, all buffers were supplemented with 1 mM EGTA. Cells were lysed using a tip sonicator (Branson Sonifier 450), and the lysate was centrifuged at 25,000 *× g* for 25 min. The supernatant was then filtered through a 0.22 μm syringe filter (Millipore-Sigma) and subsequently loaded onto an equilibrated HisTrap column (Cytiva) using an ÄKTA start™ fast protein liquid chromatography system. The column was washed with 15 column volumes of wash buffer (50 mM Tris-HCl (pH 7.4), 300 mM NaCl, and 25 mM imidazole). The protein was then eluted with 10 column volumes of elution buffer (50 mM Tris-HCl (pH 7.4), 300 mM NaCl, and 250 mM imidazole) and collected in 1 mL fractions.

Protein purity was assessed for each fraction by SDS-PAGE. Fractions containing high concentrations of the target protein were pooled and dialyzed against 1.8 L of dialysis buffer (20 mM Tris-HCl (pH 7.4), 25 mM NaCl, and 1 mM EDTA) overnight at 4 °C. The protein was concentrated and simultaneously buffer-exchanged into storage buffer (20 mM Tris-HCl (pH 7.4), 25 mM NaCl, 1 mM EDTA, and 10% (v/v) glycerol) using an Amicon® Ultra centrifugal filter (Millipore-Sigma). Protein concentration was measured using a NanoDrop (Thermo Fisher Scientific) with extinction coefficients predicted by Benchling. The protein was then aliquoted, flash-frozen, and stored at −80 °C until use.

### Small unilamellar vesicle (SUV) generation

SUVs were prepared by thin-film hydration followed by extrusion. Lipids dissolved in chloroform (1 μmol total) were mixed at the molar ratios specified in **Supplementary Table S1**. The lipids were dried into a uniform film under a gentle stream of argon gas and then dried under vacuum for 30 min to remove any remaining chloroform. The film was hydrated with 0.5 mL of 1× PBS, then thoroughly vortexed and bath-sonicated for 15 min. The suspension was subsequently extruded 13 times through a membrane with a pore size of 100 nm using a liposome extruder (Avanti Polar Lipids) to generate SUVs with a 2 mM lipid stock concentration.

### Supported bilayer with access reservoir (SUPER) template generation

SUPER-templated beads were prepared following a published protocol ^45^. For SUPER template formation, SUVs (50 μL of a suspension containing 1 mM lipid) were fused onto 5-μm silica beads (4 μL of a 10% (w/v) suspension; Bangs Laboratories) in a total reaction volume of 100 μL containing 1 M NaCl. The SUPER templates were washed twice with PBS by centrifugation at 200 *× g* for 2 minutes per wash and then resuspended in 20 μL of 1× PBS, yielding a final concentration of approximately 1.4 × 10^8^ beads/mL. The SUPER template stock suspension was stored at 4 °C or on ice and used within 24 hours of preparation.

### Synthetic cell preparation

Synthetic cells were generated using the continuous droplet interface crossing encapsulation (cDICE) method or the inverted emulsion method. Vesicles were generated using cDICE following a previously published protocol ^32^. Briefly, a lipid-in-oil mixture was prepared at a final lipid concentration of 0.25 mg/mL with a DOPC:Chol ratio of 7:3. Chloroform was added to the lipid stock at 63.5 μL per 1 mL of oil mixture, followed by the addition of silicone and mineral oil (Sigma-Aldrich) pre-mixed at a 4:1 ratio (v/v). The vial was tightly capped, vortexed for 30 s, and bath-sonicated for 15 min. The mixture was then heated in an oven at 50 °C for 30 min before use. The outer solution was PBS for CAPS cleavage experiments and HEPES–Tris buffer (osmolarity of 300 mOsm) for both CAPS delivery experiments. For CAPS cleavage experiments, 25 μL of inner solution was prepared containing 5 μM CAPS_SNAP_ or CAPS_SNAP-ΔCPP_, BG-conjugated SUVs at a final lipid concentration of 1 mM, 7% (v/v) OptiPrep™ density solution, 450 nM purified calpain-1, and 0.6 mM EGTA. For CAPS delivery experiments, 25 μL of inner solution was prepared containing 4 μM CAPS_SNAP-FLAG_, CAPS_SNAP-FLAG-ΔCPP_, or CAPS_SNAP-HiBiT_, BG-conjugated SUVs at a final lipid concentration of 1 mM, 20% (v/v) OptiPrep™ density solution, 450 nM purified calpain-1, and 0.6 mM EGTA. The osmolarity of both inner solutions was adjusted to approximately 270–280 mOsm.

A 3D-printed cylindrical cDICE chamber was mounted on a tabletop stirring motor rotating at 1,200 rpm. The chamber was filled sequentially with 400 μL of outer solution and 2.1 mL of lipid-in-oil mixture, then allowed to rotate for at least 2 min to establish the oil–water interface. Next, 700 μL of lipid-in-oil mixture was added to the tube containing the inner solution. A water-in-oil emulsion was generated using the washboard method, in which the tube was rapidly dragged along a tube rack multiple times to induce vibration. Emulsification was considered complete when the mixture became visibly opaque and no aqueous solution remained at the bottom of the tube. The emulsion was then added dropwise to the cDICE chamber, which was then allowed to rotate for another 30 s before the vesicles were collected.

For CAPS delivery experiments, collected vesicles were washed three times with fresh outer solution by centrifugation at 500 *× g* for 5 minutes per wash to remove unencapsulated inner solution. A dilution greater than 100,000-fold of unencapsulated inner solution in the final outer solution was achieved before the synthetic cells were used in experiments. Only preparations that yielded visible synthetic cell pellets after washing were used for subsequent experiments.

PEG-passivated synthetic cells were generated using the inverted emulsion method ^33^. POPC lipids dissolved in chloroform (1 μmol total) were added to a glass vial and dried under a stream of argon to remove the chloroform. Mineral oil (2 mL; Sigma-Aldrich) was then added, and the dried lipid film was dispersed by vigorous vortexing. The lipid-in-oil mixture was sonicated for 20 min in a heated sonication bath set to 60 °C and then stored at 50 °C until use. The outer solution was PBS in all cases. In a 1.5 mL tube, 300 μL of lipid-in-oil mixture was carefully layered over 400 μL of outer solution and incubated at room temperature for 5 min to allow a lipid monolayer to form at the interface. In a separate tube, 20 μL of inner solution was prepared containing 5 μM CAPS_SNAP-ΔCPP_, BG-conjugated SUVs at a final lipid concentration of 1 mM, 50 μM cholesterol-conjugated PEG_2K_ (Creative PEGWorks), 7% (v/v) OptiPrep™ density solution, 450 nM purified calpain-1, and 0.5 mM EGTA. Next, 600 μL of lipid-in-oil mixture was layered over the inner solution, which was emulsified using the washboard method described above for cDICE preparation. The emulsion was carefully layered onto the oil phase in the tube containing the oil–water interface. The tube was centrifuged at 2,500 *× g* for 10 min. Finally, the oil layer was carefully removed, and the GUVs were collected by pipetting 50 μL from the bottom of the tube.

### CAPS cleavage assays in SUPER templates

For CAPS pre-cleavage assays, 5 μM CAPS_His6_, CAPS_His6-ΔCCS_, or CAPS_SNAP_ was incubated with 225 nM calpain-1 in a 40 μL reaction containing either 1 mM CaCl_2_ to activate calpain or no CaCl_2_ to maintain calpain in an inactive state. The remaining volume was made up with PBS. Reactions were incubated for 30 min. Unless otherwise stated, all incubation steps were performed at room temperature. Subsequently, 1 μL of SUPER template stock suspension was added, and the mixture was incubated for 15 min. Ni-NTA-functionalized SUPER templates were used with pre-cleaved CAPS_His6_ or CAPS_His6-ΔCCS_, and BG-functionalized SUPER templates were used with pre-cleaved CAPS_SNAP_. The reaction mixture was then diluted with PBS to a final volume of 150 μL, and 30 μL was transferred to one well of a 384-well imaging plate for each condition followed by confocal imaging.

For calpain cleavage assays with CAPS_His6_ or CAPS_His6-ΔCCS_, 1 μL of Ni-NTA-functionalized SUPER template stock suspension was mixed with 5 μM CAPS_His6_ or CAPS_His6-ΔCCS_ in a 40 μL reaction, with the remaining volume made up with PBS. After incubation for 15 min, 110 μL of PBS was added, and 30 μL of the mixture was transferred to one well of a 384-well imaging plate for each condition. Following initial imaging, 1 mM CaCl_2_ and 225 nM calpain were added to the active calpain condition, and 225 nM calpain alone was added to the inactive condition. Each condition was imaged after 30 min and 2 h incubation.

For calpain cleavage assays with CAPS_SNAP_, 1 μL of BG-functionalized SUPER template stock suspension was mixed with 5 μM CAPS_SNAP_ in a 40 μL reaction, with the remaining volume made up with PBS. After incubation for 15 min, 110 μL of PBS was added, and 30 μL of the mixture was transferred to one well of a 384-well imaging plate for each condition. The active calpain condition received 1 mM CaCl_2_ and 225 nM calpain, the inactive condition received 225 nM calpain alone, and the control condition received neither reagent. Each condition was imaged after 1 h incubation.

### CAPS cleavage assays in synthetic cells

For calpain cleavage of CAPS_SNAP_ in PEG-passivated synthetic cells, synthetic cells were generated using the inverted emulsion method as described above. For calpain cleavage of CAPS_SNAP_ and CAPS_SNAP-ΔCCS_ in synthetic cells, synthetic cells were generated using the cDICE method as described above.

For each biological replicate, a single synthetic cell preparation was diluted with PBS to a total volume of 150 μL and distributed equally among three wells of a 96-well imaging plate. Synthetic cells were allowed to settle at the bottom of the wells for 10 min, after which each well was imaged before treatment. The three wells then received one of the following treatments: 1 mM CaCl_2_ alone, 1 mM CaCl_2_ with 2.5 μM A23187, or neither reagent. For PEG-passivated synthetic cells, post-cleavage imaging was performed after 2 hours of incubation under each condition. All other synthetic cell CAPS cleavage experiments were imaged after 100 and 200 minutes of incubation under each condition.

### R-GECO bulk fluorescence assay

Bulk fluorescence reactions were prepared in Tris–HEPES buffer (300 mOsm) containing 18.5 μM R-GECO1.2 and 0.6 mM EGTA. Each 20 μL reaction was transferred to a well of a 384-well imaging plate. Following the addition of 1mM CaCl_2_, the plate was immediately read on the Cytation 5 plate reader (BioTek) (Ex/Em = 558/585) every 30 seconds for 30 min.

### R-GECO encapsulation in synthetic cells

Purified R-GECO1.2 was encapsulated in synthetic cells generated using the cDICE method. The inner solution contained 18.5 μM R-GECO1.2, 0.6 mM EGTA, 20% OptiPrep™, and BG-functionalized SUVs at a final lipid concentration of 1 mM. Following encapsulation, each synthetic cell preparation was divided into three conditions: no perturbation, addition of 1 mM CaCl_2_ to the outer solution, and addition of both 1 mM CaCl_2_ and 2.5 μM A23187 to the outer solution. Each condition was imaged after 30 min of incubation.

### Capturing released CAPS using Anti-FLAG agarose beads

Synthetic cells containing either CAPS_SNAP-FLAG_ or CAPS_SNAP-FLAG-ΔCPP_ were prepared and washed as described in the “Synthetic cell preparation” section. Each preparation was distributed equally among three wells of a 96-well imaging plate, with a total volume of 50 μL per well. Anti-FLAG® M2 magnetic beads (Sigma-Aldrich) were then added to each well at 0.5% (v/v). The three wells received 1 mM CaCl_2_ alone, both 1 mM CaCl_2_ and 2.5 μM A23187, or neither reagent. After incubation for 17 h, the Anti-FLAG beads were imaged, and mCherry fluorescence on the bead surfaces was analyzed.

### NanoBiT bulk bioluminescence assays

Bulk bioluminescence reactions were prepared in Tris–HEPES buffer (300 mOsm) containing 100 nM CAPS_SNAP-HiBiT_ and furimazine stock solution (Promega) diluted 50-fold. The reactions were thoroughly mixed, and 20 μL of each reaction was transferred to a well of a 384-well imaging plate. LgBiT (1 μM) was added to the +LgBiT conditions, whereas control conditions contained no LgBiT. Luminescence was recorded immediately using a Cytation 5 plate reader (BioTek) and monitored at 1-min intervals for 30 min. A luminescence spectral scan was then acquired from 350 to 600 nm in 10-nm increments. Both measurements used an integration time of 1 s and a gain of 135.

### HiBiT release in synthetic cells

Synthetic cells containing CAPS_SNAP-HiBiT_ were prepared and washed as described in the “Synthetic cell preparation” section. Each preparation was distributed equally among three PCR tubes, with a total volume of 50 μL per tube. The three tubes received 1 mM CaCl_2_ alone, both 1 mM CaCl_2_ and 2.5 μM A23187, or neither reagent. After incubation for 100 min, each tube was centrifuged at 500 *× g* for 5 min to pellet the synthetic cells. The top 40 μL of supernatant was collected and transferred to a well of a 384-well imaging plate. Next, furimazine (Promega) was added at a 50-fold dilution from stock. The mixture was shaken and incubated for 5 min. Purified LgBiT was then added at 1 μM, and luminescence measurements were initiated immediately using a Cytation 5 imaging multimode plate reader (BioTek) with an integration time of 1 s and a gain of 135. Measurements were collected every minute for 20 min, during which the luminescence in each well reached a peak and then gradually decreased. The peak luminescence for each well was recorded and analyzed.

### Confocal imaging

All fluorescence images were acquired using an Olympus IX-81 inverted microscope equipped with a spinning disk confocal system (Yokogawa CSU-X1) and a solid-state laser module (Solamere Technology, controlled via National Instruments DAQmx). The system included an iXON3 electron-multiplying CCD camera (Andor Technology) and a 60×/1.42 Plan-Apo N oil-immersion objective (Olympus). Image acquisition parameters were controlled using MetaMorph software (Molecular Devices). Fluorescence signals from NBD-PE, and mCherry or R-GECO were acquired sequentially using laser excitation at 488 and 561 nm, respectively. Emission was collected using a Semrock quad-band bandpass filter.

For SUPER template experiments, exposure times were 1,500 ms with 488 nm excitation and 500 ms with 561 nm excitation. For synthetic cell experiments, typical exposure times were 1,000 ms with 488 nm excitation, 1,000 ms with 561 nm excitation for mCherry imaging, and 250 ms with 561 nm excitation for R-GECO imaging. For anti-FLAG magnetic bead imaging, typical exposure times were 1,500 ms with 561 nm excitation and 300 ms for brightfield image acquisition.

### Data analyses

All fluorescence images were analyzed by a custom Python script that adjusts the min/max, brightness and contrast of each image, assigns each channel a RGB pseudo color and adding a 10 μm scale bar, and then exporting them as a RGB image file. SDS-PAGE images were analyzed with ImageJ.

Quantitative image analysis was conducted using a semi-automated analysis pipeline that streamlined the following processes: (1) the segmentation of synthetic cells, SUPER templates, and Anti-FLAG agarose beads via Cellpose, (2) the quantification of fluorescence on the membrane and lumen of each synthetic cell and its local background fluorescence, (3) calculating metrics like the membrane enrichment ratio and membrane localization of fluorescence signals, (4) plotting the metrics and conducting significance tests. This pipeline contains manual verification steps after both segmentation and membrane/lumen/background area assignments for each synthetic cell. This ensures image analysis errors are corrected before plotting. The analysis pipeline is described in detail in the **Supplementary Notes**. All custom scripts used in this study are available on GitHub (https://github.com/SamuelChen-U-M/quantitative-vesicle-analysis) ^46^.

All plate reader fluorescence and bioluminescence data were analyzed using Microsoft Excel. Bar graphs were generated using the quantitative image analysis pipeline, whereas the line graph in Figure S6 was generated using OriginPro. Error bars in all plots represent the standard deviation for each condition across independent replicate means.

### Statistical Analyses

The experimental methods and corresponding figure legends describe data processing, including normalization and any applicable exclusion criteria. No observations were excluded solely because they were statistical outliers. Each experiment included at least three independent biological replicates. The figure legends report the number of biological replicates included in each analysis and specify how the data are summarized. The symbol *n* denotes the total number of SUPER templates, synthetic cells, agarose beads or bulk measurements made per condition across those replicates. For statistical testing, all measurements within each biological replicate were averaged separately by condition. A custom Python script in the analysis pipeline described above compared the resulting means using two-sided paired *t*-tests. Each pair comprised the two condition means from the same synthetic cell or SUPER template preparation. The plots report Holm-adjusted *P* values for the two comparisons in Figure 3I and Figure 4E and unadjusted *P* values for all other comparisons.

## Acknowledgements

The authors would like to thank Noah Black (Columbia University, USA) for help with experiments, and Hossein Moghimianavval for providing the purified LgBiT (Boston University, USA). This work is funded by the National Institutes of Health (grant nos. R01-EB030031 and R01-GM163198). S.J.C also acknowledges support by the Rackham Predoctoral Fellowship. Any opinion, findings, and conclusions or recommendations expressed in this material are those of the authors and does not necessarily represent the official views of the funding entities.

## Notes

### Competing Interest Statement

The authors have declared no competing interest.

