## Supporting Information for "Calcium-activated protein secretion for controlled delivery with synthetic cells"

* E-mail: Allen P. Liu: allenliu@umich.edu

### Supplementary Figures

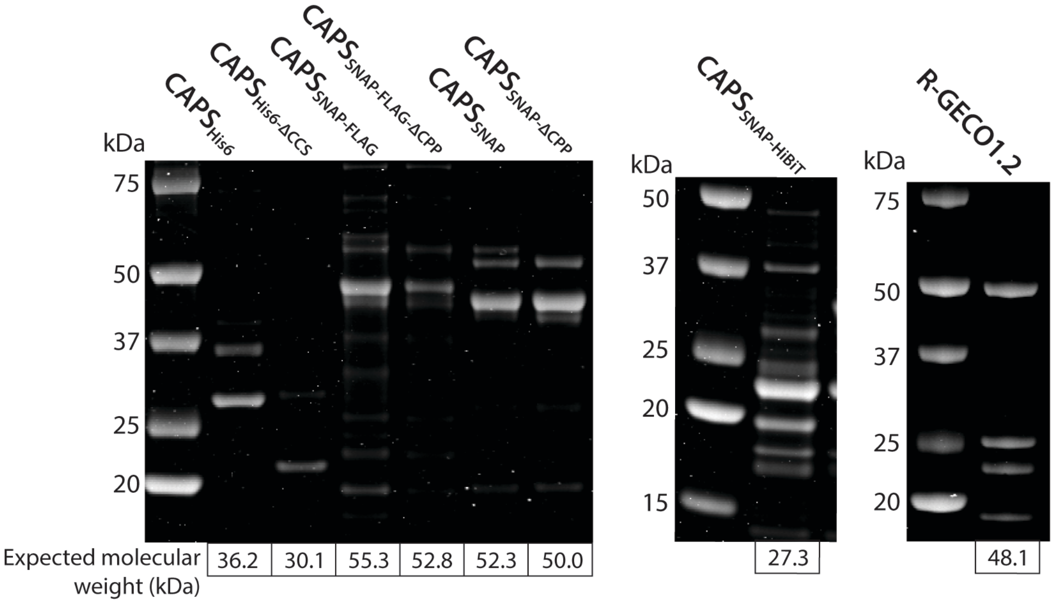



**Supplementary Fig. 1: In-gel fluorescence imaging after Coomassie staining for all purified variants of CAPS as well as R-GECO1.2.** Left lane of each gel shows the ladder. The bottom table shows the expected molecular weight of each construct in kDa.

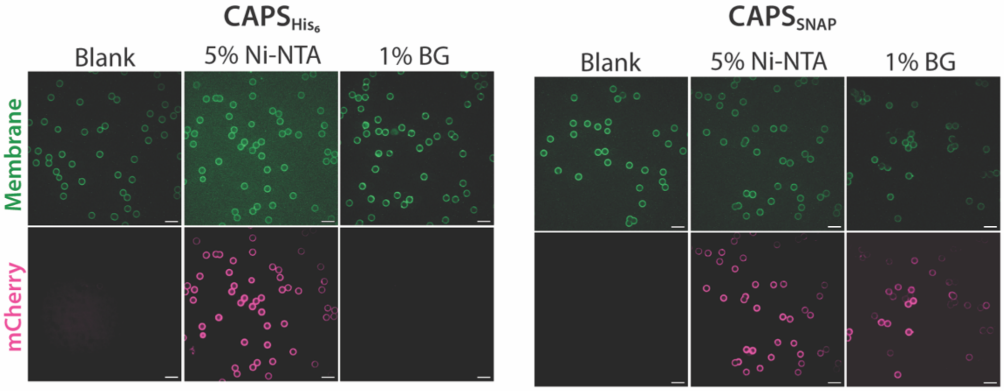


**Supplementary Fig. 2. The membrane immobilization modules of $CAPS_{His6}$ and $CAPS_{SNAP}$ determine their binding specificity for SUPER template membranes.** Representative fluorescence images show the two constructs after incubation with SUPER templates of different lipid compositions. $CAPS_{His6}$ binds only to templates containing Ni-NTA-functionalized lipids, consistent with $His_6$ being its sole membrane immobilization module. $CAPS_{SNAP}$ binds to templates containing either Ni-NTA-functionalized or benzylguanine (BG)-functionalized lipids, consistent with the presence of both $His_6$ and SNAP-tag in this construct. Neither construct binds to SUPER templates lacking functionalized lipids. Scale bars are 10 µm.

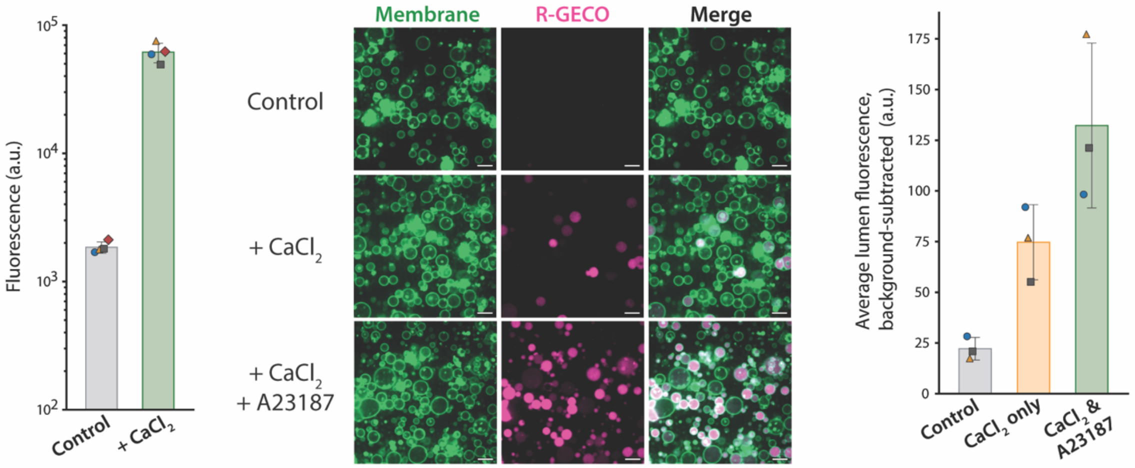



**Supplementary Fig. 3. Encapsulated R-GECO reveals calcium influx into synthetic cells mediated by the calcium ionophore A23187. (Left)** Steady-state R-GECO fluorescence after 30 min of incubation in bulk without added calcium (control) or with 1 mM $CaCl_2$ (+$CaCl_2$) ($n$ = 4 independent measurements per condition). Mean R-GECO fluorescence with calcium is roughly 33 times higher than without calcium (61530 a.u. vs. 1848 a.u., respectively). **(Middle)** Representative confocal fluorescence images of synthetic cells containing R-GECO after 30 min of incubation under three conditions: neither reagent added (control), calcium alone (+ $CaCl_2$), or calcium plus A23187 (+ $CaCl_2$ + A23187). A higher proportion of synthetic cells exhibited detectable R-GECO fluorescence with calcium plus A23187 than with calcium alone. Some synthetic cells also exhibited bright R-GECO fluorescence with calcium alone, suggesting that their membranes permitted calcium entry even in the absence of A23187. **(Right)** Mean background-subtracted R-GECO fluorescence in the lumen after 30 min of incubation. Mean lumen fluorescence was higher with calcium plus A23187 than with calcium alone ($n$ = 134–157 synthetic cells per condition across three independent replicates). All scale bars, 10 µm.

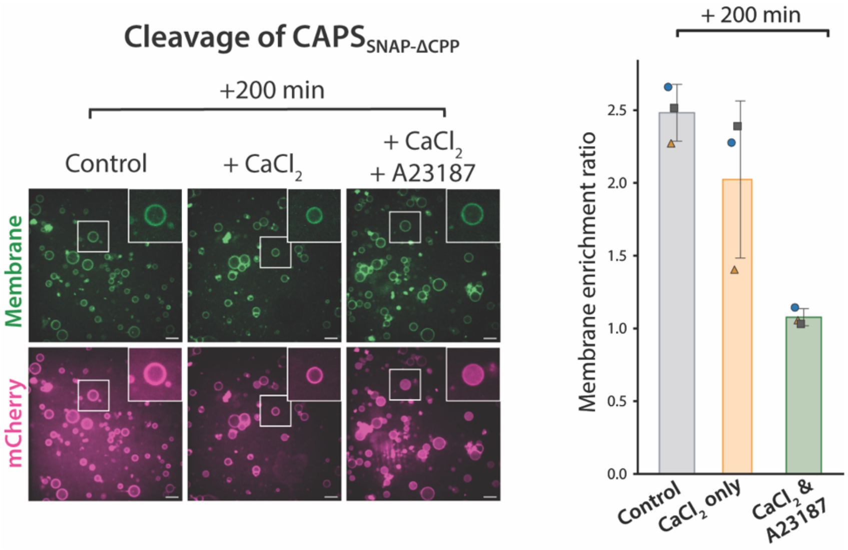


**Supplementary Fig. 4. Calpain-mediated cleavage of $CAPS_{SNAP-ΔCPP}$ in synthetic cells after 200 min of incubation. (Left)** Representative confocal fluorescence images of synthetic cells containing $CAPS_{SNAP-ΔCPP}$ after incubation with neither reagent (control), calcium alone (+ $CaCl_2$), or calcium plus A23187 (+ $CaCl_2$ + A23187). mCherry redistributed from the membrane to the lumen only after A23187-triggered calcium influx. **(Right)** Mean membrane enrichment ratios for mCherry in synthetic cells containing $CAPS_{SNAP-ΔCPP}$ after 200 min of incubation. Membrane enrichment decreased significantly only in the presence of both calcium and A23187 ($n$ = 115–129 synthetic cells per condition across three independent replicates). All scale bars, 10 µm.

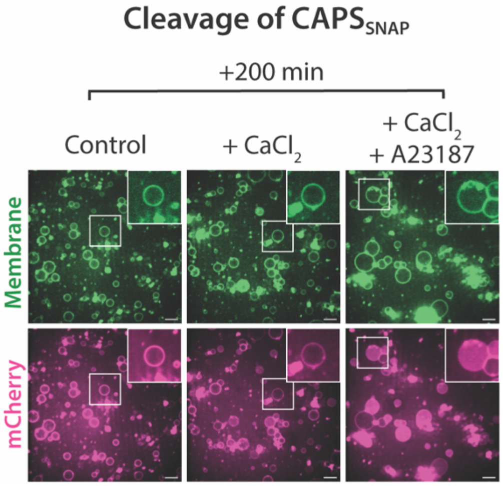


**Supplementary Fig. 5. Calpain-mediated cleavage of $CAPS_{SNAP}$ in synthetic cells after 200 min of incubation.** Representative confocal fluorescence images show synthetic cells containing $CAPS_{SNAP}$ after incubation with neither reagent (control), calcium alone (+ $CaCl_2$), or calcium plus A23187 (+ $CaCl_2$ + A23187). mCherry redistributed from the membrane to the lumen only after A23187-triggered calcium influx. All scale bars, 10 µm.

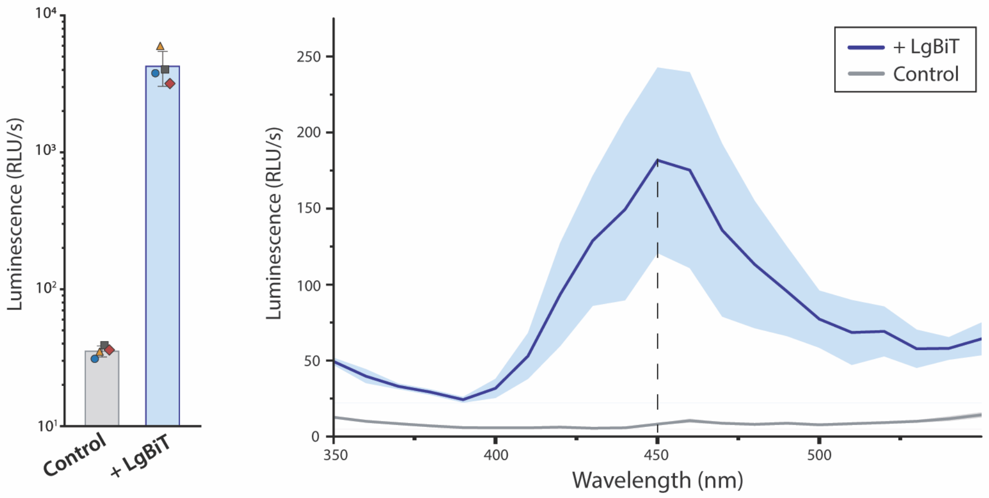


**Supplementary Fig. 6: Nano-Glo assay in bulk with $CAPS_{HiBiT}$. (Left)** Bioluminescence observed in bulk after either 100 nM $CAPS_{HiBiT}$ was combined with 1 µM LgBiT and furimazine (+LgBiT), or only $CAPS_{HiBiT}$ and furimazine were present (Control) ($n$ = 4 independent measurements per condition). **(Right)** Luminescence spectral scan of +LgBiT and Control conditions between wavelengths of 350 – 550 nm showed luminescence from the reconstituted NanoBiT peaked at 450 nm ($n$ = 4 independent measurements per condition).

### Supplementary Tables

#### Table S1: List of SUV lipid compositions used

| SUV type | Lipid composition |
| --- | --- |
| BG SUV | 68.8% DOPC, 30% Chol, 1% DOPE-PEG2K-BG, 0.2% NBD-PE |
| Ni-NTA SUV | 64.8% DOPC, 30% Chol, 5% DGS-Ni-NTA, 0.2% NBD-PE |
| Blank SUV | 69.8% DOPC, 30% Chol, 0.2% NBD-PE |

#### Table S2: List of all generated constructs and primers used for cloning

| Construct | Primers | Template DNA (source) |
| --- | --- | --- |
| pET-24(+)-$CAPS_{\text{His6- ΔCCS}}$ | **FWD:** GGCTCGGGTCATCATCATCATCATCATTAACTC<br>**REV:** ACCACCGCCCTTGTAAAGTTCATC | pET-24(+)-$CAPS_{\text{His6}}$ |
| pET-24(+)-$CAPS_{\text{SNAP- ΔCPP}}$ | **FWD:** GTGTCTAAGGGTGAAGAGG<br>**REV:** CATAAAAAACCTCCTTACTTTCTGG | pET-24(+)-$CAPS_{\text{SNAP}}$ |
| pET-24(+)-$CAPS_{\text{SNAP-FLAG ΔCPP}}$ | **FWD:** GTGTCTAAGGGTGAAGAGG<br>**REV:** CATAAAAAACCTCCTTACTTTCTGG | pET-24(+)-$CAPS_{\text{SNAP-FLAG}}$ |
| pET-24(+)-$CAPS_{\text{SNAP-HiBiT}}$ | **Linearized construct assembled via 2 step PCR.**<br>**FWD1:** GAACCGTTGTTCGCAGAGCG<br>**REV1:** CTTCTTCCACTTCATCCGACGATTTTG<br>**FWD2:** CTTTTCAAGAAAATATCTGGCGGTGGTGGCAGCGGCGAACCGTTGTTCGCAGAGCG<br>**REV2:** GCGCCACCCTGAGACACCTGATCCACCACCGCCCTTCTTCCACTTCATCCGACGATTTTG | pET-24(+)-$CAPS_{\text{SNAP}}$ |

#### Table S3: Cellpose segmentation parameters for each sample type

| Specimen | Flow QC threshold | Cell probability threshold | Minimum mask area |
| --- | --- | --- | --- |
| SUPER templates | 0.4 | 0 | 30 pixels |
| Synthetic cells | 0.4 | 0 | 30 pixels |
| Anti-FLAG beads | 0.4 | 1 | 5,000 pixels |

### Supplementary Notes

#### 1. DNA sequences

The DNA sequences are color-coded as follows: SNAP-tag in yellow, FLAG-tag in orange, mCherry in red, calpain cleavage sequence in green, HiBiT in blue, CPP in cyan, and linkers in gray.

##### 1.1 Inserts cloned into a pET-24(+) backbone

###### 1.1.1 $CAPS_{His6}$

AGAAAGTAAGGAGGTTTTTTATGCGGCAGATTAAAATATGGTTCCAGAACCGCCGTATGAAAT
GGAAGAAAGTCTCAAAAGGAGAGGAAGATAACATGGCCATAATTAAGGAATTTATGAGATTC
AAGGTGCATATGGAAGGGTCCGTGAACGGCCACGAGTTCGAAATAGAGGGAGAGGGTGAG
GGCCGTCCGTATGAAGGAACTCAGACAGCAAAACTGAAGGTGACCAAGGGTGGCCCCTTA
CCTTTCGCGTGGGACATCCTCAGCCCACAGTTTATGTACGGCTCAAAGGCGTACGTAAAGC
ACCCGGCCGATATTCCGGACTACCTGAAACTGAGCTTCCCAGAGGGGTTCAAGTGGGAAC
GAGTAATGAATTTTGAGGATGGCGGCGTCGTCACCGTTACTCAGGACAGCTCATTACAGGA
CGGTGAATTTATATATAAGGTTAAACTGCGCGGAACCAACTTCCCGAGCGACGGCCCCGTAA
TGCAGAAGAAAACAATGGGTTGGGAAGCGAGTAGTGAACGTATGTATCCAGAGGACGGTGC
ACTGAAGGGTGAAATAAAGCAGCGTCTGAAGCTCAAGGATGGTGGACATTATGATGCTGAG
GTTAAAACGACCTATAAGGCGAAGAAACCCGTTCAGCTTCCCGGGGCTTACAACGTCAATAT
CAAACTGGATATTACCAGCCATAACGAAGACTATACCATCGTCGAACAGTACGAGCGAGCCG
AGGGTCGGCATTCTACGGGCGGGATGGATGAACTTTACAAGGGCGGTGGTGGCTCGGGC
GAGCCTCTGTTTGCCGAACGTAAGGGCGGTGGTGGCGGCTCAGGAATGGACGAAAAGACT
ACAGGCTGGAGAGGTGGACACGTGGTAGAAGGTCTCGCTGGAGAGCTGGAGCAATTGAG
AGCACGCTTGGAGCATCACCCGCAAGGCCAGCGTGAGCCTGGTGGTGGTGGCTCGGGTC
ATCATCATCATCATCATTAA

##### 1.1.2 $CAPS_{His6-ΔCCS}$

AGAAAGTAAGGAGGTTTTTTATGCGGCAGATTAAAATATGGTTCCAGAACCGCCGTATGAAAT
GGAAGAAAGTCTCAAAAGGAGAGGAAGATAACATGGCCATAATTAAGGAATTTATGAGATTC
AAGGTGCATATGGAAGGGTCCGTGAACGGCCACGAGTTCGAAATAGAGGGAGAGGGTGAG
GGCCGTCCGTATGAAGGAACTCAGACAGCAAAACTGAAGGTGACCAAGGGTGGCCCCTTA
CCTTTCGCGTGGGACATCCTCAGCCCACAGTTTATGTACGGCTCAAAGGCGTACGTAAAGC
ACCCGGCCGATATTCCGGACTACCTGAAACTGAGCTTCCCAGAGGGGTTCAAGTGGGAAC
GAGTAATGAATTTTGAGGATGGCGGCGTCGTCACCGTTACTCAGGACAGCTCATTACAGGA
CGGTGAATTTATATATAAGGTTAAACTGCGCGGAACCAACTTCCCGAGCGACGGCCCCGTAA
TGCAGAAGAAAACAATGGGTTGGGAAGCGAGTAGTGAACGTATGTATCCAGAGGACGGTGC
ACTGAAGGGTGAAATAAAGCAGCGTCTGAAGCTCAAGGATGGTGGACATTATGATGCTGAG
GTTAAAACGACCTATAAGGCGAAGAAACCCGTTCAGCTTCCCGGGGCTTACAACGTCAATAT
CAAACTGGATATTACCAGCCATAACGAAGACTATACCATCGTCGAACAGTACGAGCGAGCCG
AGGGTCGGCATTCTACGGGCGGGATGGATGAACTTTACAAGGGCGGTGGTGGCTCGGGTC
ATCATCATCATCATCATTAA

##### 1.1.3 $CAPS_{SNAP}$

AGAAAGTAAGGAGGTTTTTTATGCGTCAAATAAAGATTTGGTTTCAAAATCGTCGGATGAAGT
GGAAGAAGGTGTCTAAGGGTGAAGAGGACAATATGGCTATTATAAAAGAGTTCATGCGCTTT
AAAGTACACATGGAAGGAAGTGTTAATGGTCATGAATTTGAGATTGAAGGGGAAGGGGAAG
GTAGACCATACGAGGGTACCCAAACTGCGAAGCTTAAAGTAACTAAAGGCGGGCCGCTGCC
ATTTGCATGGGATATATTATCCCCGCAATTCATGTATGGTTCTAAAGCATATGTGAAACATCCT
GCGGACATACCTGATTATCTCAAGTTATCATTTCCGGAAGGATTTAAATGGGAGCGTGTTATG
AACTTCGAAGACGGTGGAGTAGTTACAGTGACCCAAGATTCGTCGCTGCAAGATGGAGAGT
TCATTTACAAAGTGAAGTTACGTGGTACAAATTTTCCATCTGATGGTCCGGTCATGCAGAAGA
AGACCATGGGGTGGGAAGCTTCATCGGAGCGCATGTACCCGGAAGATGGCGCTTTAAAAG

GAGAGATTAAACAAAGACTTAAACTGAAAGACGGTGGTCACTACGACGCAGAAGTCAAGAC
CACATACAAAGCCAAGAAGCCGGTCCAATTGCCGGGTGCGTATAATGTGAACATTAAGCTCG
ACATCACTTCTCACAATGAGGATTACACAATAGTGGAGCAATATGAACGTGCTGAAGGGCGT
CACAGCACTGGCGGTATGGACGAGCTGTATAAAGGTGGCGGCGGTTCTGGTGAACCGTTG
TTCGCAGAGCGAAAAGGCGGCGGCGGTGGGTCCGGTTCCGGTTCTGAAACACCTGGTACT
AGCGAGTCCGCGGATAAGGATTGTGAGATGAAGAGAACTACTTTAGATTCCCCACTCGGGA
AGCTTGAGTTGAGTGGTTGTGAGCAAGGATTACATGAGATTATTTTCTTAGGGAAGGGAACA
TCCGCCGCAGATGCAGTCGAGGTTCCTGCCCCGGCTGCAGTTTTAGGTGGACCTGAGCCT
TTAATGCAAGCCACTGCCTGGCTTAATGCTTATTTTCATCAACCAGAGGCCATTGAGGAGTTT
CCCGTCCCAGCCTTGCACCATCCCGTCTTCCAACAAGAGTCATTTACTAGACAAGTCTTATG
GAAGCTTCTTAAGGTCGTTAAGTTTGGTGAGGTAATATCCTACTCCCATCTTGCAGCTTTGG
CCGGAAATCCTGCAGCTACTGCAGCCGTAAAGACAGCCCTTTCAGGTAATCCAGTTCCTATT
TTAATTCCATGTCACCGTGTCGTCCAAGGGGACTTAGATGTTGGTGGATACGAGGGCGGTT
TGGCCGTTAAAGAGTGGTTATTAGCTCACGAGGGACATCGGTTGGGAAAGCCAGGTCTTGG
TGGCGGCGGCGGATCTGGCCACCACCACCACCACCACTAATGA

##### 1.1.4 $CAPS_{SNAP-\Delta CPP}$

AGAAAGTAAGGAGGTTTTTTATGGTGTCTAAGGGTGAAGAGGACAATATGGCTATTATAAAAG
AGTTCATGCGCTTTAAAGTACACATGGAAGGAAGTGTTAATGGTCATGAATTTGAGATTGAAG
GGGAAGGGGAAGGTAGACCATACGAGGGTACCCAAACTGCGAAGCTTAAAGTAACTAAAGG
CGGGCCGCTGCCATTTGCATGGGATATATTATCCCCGCAATTCATGTATGGTTCTAAAGCATA
TGTGAAACATCCTGCGGACATACCTGATTATCTCAAGTTATCATTTCCGGAAGGATTTAAATG
GGAGCGTGTTATGAACTTCGAAGACGGTGGAGTAGTTACAGTGACCCAAGATTCGTCGCTG
CAAGATGGAGAGTTCATTTACAAAGTGAAGTTACGTGGTACAAATTTTCCATCTGATGGTCC
GGTCATGCAGAAGAAGACCATGGGGTGGGAAGCTTCATCGGAGCGCATGTACCCGGAAGA
TGGCGCTTTAAAAGGAGAGATTAAACAAAGACTTAAACTGAAAGACGGTGGTCACTACGAC

GCAGAAGTCAAGACCACATACAAAGCCAAGAAGCCGGTCCAATTGCCGGGTGCGTATAATG
TGAACATTAAGCTCGACATCACTTCTCACAATGAGGATTACACAATAGTGGAGCAATATGAAC
GTGCTGAAGGGCGTCACAGCACTGGCGGTATGGACGAGCTGTATAAAGGTGGCGGCGGTT
CTGGTGAACCGTTGTTCGCAGAGCGAAAAGGCGGCGGCGGTGGGTCCGGTTCCGGTTCT
GAAACACCTGGTACTAGCGAGTCCGCGGATAAGGATTGTGAGATGAAGAGAACTACTTTAG
ATTCCCCACTCGGGAAGCTTGAGTTGAGTGGTTGTGAGCAAGGATTACATGAGATTATTTTC
TTAGGGAAGGGAACATCCGCCGCAGATGCAGTCGAGGTTCCTGCCCCGGCTGCAGTTTTA
GGTGGACCTGAGCCTTTAATGCAAGCCACTGCCTGGCTTAATGCTTATTTTCATCAACCAGA
GGCCATTGAGGAGTTTCCCGTCCCAGCCTTGCACCATCCCGTCTTCCAACAAGAGTCATTT
ACTAGACAAGTCTTATGGAAGCTTCTTAAGGTCGTTAAGTTTGGTGAGGTAATATCCTACTCC
CATCTTGCAGCTTTGGCCGGAAATCCTGCAGCTACTGCAGCCGTAAAGACAGCCCTTTCAG
GTAATCCAGTTCCTATTTTAATTCCATGTCACCGTGTCGTCCAAGGGGACTTAGATGTTGGTG
GATACGAGGGCGGTTTGGCCGTTAAAGAGTGGTTATTAGCTCACGAGGGACATCGGTTGGG
AAAGCCAGGTCTTGGTGGCGGCGGCGGATCTGGCCACCACCACCACCACCACTAATGA

##### 1.1.5 $CAPS_{SNAP-FLAG}$

AGAAAGTAAGGAGGTTTTTTATGCGTCAAATAAAGATTTGGTTTCAAAATCGTCGGATGAAGT
GGAAGAAGGGTGGTGGAGGCAGCGTGTCTAAGGGTGAAGAGGACAATATGGCTATTATAAA
AGAGTTCATGCGCTTTAAAGTACACATGGAAGGAAGTGTTAATGGTCATGAATTTGAGATTGA
AGGGGAAGGGGAAGGTAGACCATACGAGGGTACCCAAACTGCGAAGCTTAAAGTAACTAAA
GGCGGGCCGCTGCCATTTGCATGGGATATATTATCCCCGCAATTCATGTATGGTTCTAAAGC
ATATGTGAAACATCCTGCGGACATACCTGATTATCTCAAGTTATCATTTCCGGAAGGATTTAAA
TGGGAGCGTGTTATGAACTTCGAAGACGGTGGAGTAGTTACAGTGACCCAAGATTCGTCGC
TGCAAGATGGAGAGTTCATTTACAAAGTGAAGTTACGTGGTACAAATTTTCCATCTGATGGTC
CGGTCATGCAGAAGAAGACCATGGGGTGGGAAGCTTCATCGGAGCGCATGTACCCGGAAG
ATGGCGCTTTAAAAGGAGAGATTAAACAAAGACTTAAACTGAAAGACGGTGGTCACTACGAC

GCAGAAGTCAAGACCACATACAAAGCCAAGAAGCCGGTCCAATTGCCGGGTGCGTATAATG
TGAACATTAAGCTCGACATCACTTCTCACAATGAGGATTACACAATAGTGGAGCAATATGAAC
GTGCTGAAGGGCGTCACAGCACTGGCGGTATGGACGAGCTGTATAAAGACTATAAAGACCA
TGACGGAGACTATAAGGACCACGATATAGATTATAAAGACGATGACGACAAAGGTGGCGGC
GGTTCTGGTGAACCGTTGTTCGCAGAGCGAAAAGGCGGCGGCGGTGGGTCCGGTTCCGG
TTCTGAAACACCTGGTACTAGCGAGTCCGCGGATAAGGATTGTGAGATGAAGAGAACTACTT
TAGATTCCCCACTCGGGAAGCTTGAGTTGAGTGGTTGTGAGCAAGGATTACATGAGATTATT
TTCTTAGGGAAGGGAACATCCGCCGCAGATGCAGTCGAGGTTCCTGCCCCGGCTGCAGTT
TTAGGTGGACCTGAGCCTTTAATGCAAGCCACTGCCTGGCTTAATGCTTATTTTCATCAACCA
GAGGCCATTGAGGAGTTTCCCGTCCCAGCCTTGCACCATCCCGTCTTCCAACAAGAGTCAT
TTACTAGACAAGTCTTATGGAAGCTTCTTAAGGTCGTTAAGTTTGGTGAGGTAATATCCTACT
CCCATCTTGCAGCTTTGGCCGGAAATCCTGCAGCTACTGCAGCCGTAAAGACAGCCCTTTC
AGGTAATCCAGTTCCTATTTTAATTCCATGTCACCGTGTCGTCCAAGGGGACTTAGATGTTG
GTGGATACGAGGGCGGTTTGGCCGTTAAAGAGTGGTTATTAGCTCACGAGGGACATCGGTT
GGGAAAGCCAGGTCTTGGTGGCGGCGGCGGATCTGGCCACCACCACCACCACCACTAAT
GA

##### 1.1.6 $CAPS_{SNAP\text{-}FLAG\text{-}\Delta CPP}$

AGAAAGTAAGGAGGTTTTTTATGGTGTCTAAGGGTGAAGAGGACAATATGGCTATTATAAAAG
AGTTCATGCGCTTTAAAGTACACATGGAAGGAAGTGTTAATGGTCATGAATTTGAGATTGAAG
GGGAAGGGGAAGGTAGACCATACGAGGGTACCCAAACTGCGAAGCTTAAAGTAACTAAAGG
CGGGCCGCTGCCATTTGCATGGGATATATTATCCCCGCAATTCATGTATGGTTCTAAAGCATA
TGTGAAACATCCTGCGGACATACCTGATTATCTCAAGTTATCATTTCCGGAAGGATTTAAATG
GGAGCGTGTTATGAACTTCGAAGACGGTGGAGTAGTTACAGTGACCCAAGATTCGTCGCTG
CAAGATGGAGAGTTCATTTACAAAGTGAAGTTACGTGGTACAAATTTTCCATCTGATGGTCC
GGTCATGCAGAAGAAGACCATGGGGTGGGAAGCTTCATCGGAGCGCATGTACCCGGAAGA

TGGCGCTTTAAAAGGAGAGATTAAACAAAGACTTAAACTGAAAGACGGTGGTCACTACGAC
GCAGAAGTCAAGACCACATACAAAGCCAAGAAGCCGGTCCAATTGCCGGGTGCGTATAATG
TGAACATTAAGCTCGACATCACTTCTCACAATGAGGATTACACAATAGTGGAGCAATATGAAC
GTGCTGAAGGGCGTCACAGCACTGGCGGTATGGACGAGCTGTATAAAGACTATAAAGACCA
TGACGGAGACTATAAGGACCACGATATAGATTATAAAGACGATGACGACAAAGGTGGCGGC
GGTTCTGGTGAACCGTTGTTCGCAGAGCGAAAAGGCGGCGGCGGTGGGTCCGGTTCCGG
TTCTGAAACACCTGGTACTAGCGAGTCCGCGGATAAGGATTGTGAGATGAAGAGAACTACTT
TAGATTCCCCACTCGGGAAGCTTGAGTTGAGTGGTTGTGAGCAAGGATTACATGAGATTATT
TTCTTAGGGAAGGGAACATCCGCCGCAGATGCAGTCGAGGTTCCTGCCCCGGCTGCAGTT
TTAGGTGGACCTGAGCCTTTAATGCAAGCCACTGCCTGGCTTAATGCTTATTTTCATCAACCA
GAGGCCATTGAGGAGTTTCCCGTCCCAGCCTTGCACCATCCCGTCTTCCAACAAGAGTCAT
TTACTAGACAAGTCTTATGGAAGCTTCTTAAGGTCGTTAAGTTTGGTGAGGTAATATCCTACT
CCCATCTTGCAGCTTTGGCCGGAAATCCTGCAGCTACTGCAGCCGTAAAGACAGCCCTTTC
AGGTAATCCAGTTCCTATTTTAATTCCATGTCACCGTGTCGTCCAAGGGGACTTAGATGTTG
GTGGATACGAGGGCGGTTTGGCCGTTAAAGAGTGGTTATTAGCTCACGAGGGACATCGGTT
GGGAAAGCCAGGTCTTGGTGGCGGCGGCGGATCTGGCCACCACCACCACCACCACTAAT
GA

##### 1.1.7 $CAPS_{SNAP-HiBiT}$

AGAAAGTAAGGAGGTTTTTTATGCGTCAAATAAAGATTTGGTTTCAAAATCGTCGGATGAAGT
GGAAGAAGGGCGGTGGTGGATCAGGTGTCTCAGGGTGGCGCCTTTTCAAGAAAATATCTG
GCGGTGGTGGCAGCGGCGAACCGTTGTTCGCAGAGCGAAAAGGCGGCGGCGGTGGGTC
CGGTTCCGGTTCTGAAACACCTGGTACTAGCGAGTCCGCGGATAAGGATTGTGAGATGAAG
AGAACTACTTTAGATTCCCCACTCGGGAAGCTTGAGTTGAGTGGTTGTGAGCAAGGATTACA
TGAGATTATTTTCTTAGGGAAGGGAACATCCGCCGCAGATGCAGTCGAGGTTCCTGCCCCG
GCTGCAGTTTTAGGTGGACCTGAGCCTTTAATGCAAGCCACTGCCTGGCTTAATGCTTATTT

TCATCAACCAGAGGCCATTGAGGAGTTTCCCGTCCCAGCCTTGCACCATCCCGTCTTCCAA
CAAGAGTCATTTACTAGACAAGTCTTATGGAAGCTTCTTAAGGTCGTTAAGTTTGGTGAGGTA
ATATCCTACTCCCATCTTGCAGCTTTGGCCGGAAATCCTGCAGCTACTGCAGCCGTAAAGAC
AGCCCTTTCAGGTAATCCAGTTCCTATTTTAATTCCATGTCACCGTGTCGTCCAAGGGGACT
TAGATGTTGGTGGATACGAGGGCGGTTTGGCCGTTAAAGAGTGGTTATTAGCTCACGAGGG
ACATCGGTTGGGAAAGCCAGGTCTTGGTGGCGGCGGCTCCGGACATCATCATCATCATCAT
TGA

#### 1.2 pET-24(+) backbone

CTCGAGCACCACCACCACCACCACTGAGATCCGGCTGCTAACAAAGCCCGAAAGGAAGCT
GAGTTGGCTGCTGCCACCGCTGAGCAATAACTAGCATAACCCCTTGGGGCCTCTAAACGGG
TCTTGAGGGGTTTTTTGCTGAAAGGAGGAACTATATCCGGATTGGCGAATGGGACGCGCCC
TGTAGCGGCGCATTAAGCGCGGCGGGTGTGGTGGTTACGCGCAGCGTGACCGCTACACTT
GCCAGCGCCCTAGCGCCCGCTCCTTTCGCTTTCTTCCCTTCCTTTCTCGCCACGTTCGCCG
GCTTTCCCCGTCAAGCTCTAAATCGGGGGCTCCCTTTAGGGTTCCGATTTAGTGCTTTACGG
CACCTCGACCCCAAAAAACTTGATTAGGGTGATGGTTCACGTAGTGGGCCATCGCCCTGAT
AGACGGTTTTTCGCCCTTTGACGTTGGAGTCCACGTTCTTTAATAGTGGACTCTTGTTCCAA
ACTGGAACAACACTCAACCCTATCTCGGTCTATTCTTTTGATTTATAAGGGATTTTGCCGATTT
CGGCCTATTGGTTAAAAAATGAGCTGATTTAACAAAAATTTAACGCGAATTTTAACAAAATATT
AACGCTTACAATTTAGGTGGCACTTTTCGGGGAAATGTGCGCGGAACCCCTATTTGTTTATTT
TTCTAAATACATTCAAATATGTATCCGCTCATGAATTAATTCTTAGAAAAACTCATCGAGCATCA
AATGAAACTGCAATTTATTCATATCAGGATTATCAATACCATATTTTTGAAAAAGCCGTTTCTGT
AATGAAGGAGAAAACTCACCGAGGCAGTTCCATAGGATGGCAAGATCCTGGTATCGGTCTG
CGATTCCGACTCGTCCAACATCAATACAACCTATTAATTTCCCCTCGTCAAAAATAAGGTTATC
AAGTGAGAAATCACCATGAGTGACGACTGAATCCGGTGAGAATGGCAAAAGTTTATGCATTT
CTTTCCAGACTTGTTCAACAGGCCAGCCATTACGCTCGTCATCAAAATCACTCGCATCAACC

AAACCGTTATTCATTCGTGATTGCGCCTGAGCGAGACGAAATACGCGATCGCTGTTAAAAGG

ACAATTACAAACAGGAATCGAATGCAACCGGCGCAGGAACACTGCCAGCGCATCAACAATA

TTTTCACCTGAATCAGGATATTCTTCTAATACCTGGAATGCTGTTTTCCCGGGGATCGCAGTG

GTGAGTAACCATGCATCATCAGGAGTACGGATAAAATGCTTGATGGTCGGAAGAGGCATAAA

TTCCGTCAGCCAGTTTAGTCTGACCATCTCATCTGTAACATCATTGGCAACGCTACCTTTGC

CATGTTTCAGAAACAACTCTGGCGCATCGGGCTTCCCATACAATCGATAGATTGTCGCACCT

GATTGCCCGACATTATCGCGAGCCCATTTATACCCATATAAATCAGCATCCATGTTGGAATTTA

ATCGCGGCCTAGAGCAAGACGTTTCCCGTTGAATATGGCTCATAACACCCCTTGTATTACTG

TTTATGTAAGCAGACAGTTTTATTGTTCATGACCAAAATCCCTTAACGTGAGTTTTCGTTCCA

CTGAGCGTCAGACCCCGTAGAAAAGATCAAAGGATCTTCTTGAGATCCTTTTTTTCTGCGCG

TAATCTGCTGCTTGCAAACAAAAAAACCACCGCTACCAGCGGTGGTTTGTTTGCCGGATCAA

GAGCTACCAACTCTTTTTCCGAAGGTAACTGGCTTCAGCAGAGCGCAGATACCAAATACTGT

CCTTCTAGTGTAGCCGTAGTTAGGCCACCACTTCAAGAACTCTGTAGCACCGCCTACATACC

TCGCTCTGCTAATCCTGTTACCAGTGGCTGCTGCCAGTGGCGATAAGTCGTGTCTTACCGG

GTTGGACTCAAGACGATAGTTACCGGATAAGGCGCAGCGGTCGGGCTGAACGGGGGGTTC

GTGCACACAGCCCAGCTTGGAGCGAACGACCTACACCGAACTGAGATACCTACAGCGTGA

GCTATGAGAAAGCGCCACGCTTCCCGAAGGGAGAAAGGCGGACAGGTATCCGGTAAGCGG

CAGGGTCGGAACAGGAGAGCGCACGAGGGAGCTTCCAGGGGGAAACGCCTGGTATCTTT

ATAGTCCTGTCGGGTTTCGCCACCTCTGACTTGAGCGTCGATTTTTGTGATGCTCGTCAGG

GGGGCGGAGCCTATGGAAAAACGCCAGCAACGCGGCCTTTTTACGGTTCCTGGCCTTTTG

CTGGCCTTTTGCTCACATGTTCTTTCCTGCGTTATCCCCTGATTCTGTGGATAACCGTATTAC

CGCCTTTGAGTGAGCTGATACCGCTCGCCGCAGCCGAACGACCGAGCGCAGCGAGTCAG

TGAGCGAGGAAGCGGAAGAGCGCCTGATGCGGTATTTTCTCCTTACGCATCTGTGCGGTAT

TTCACACCGCAATGGTGCACTCTCAGTACAATCTGCTCTGATGCCGCATAGTTAAGCCAGTA

TACACTCCGCTATCGCTACGTGACTGGGTCATGGCTGCGCCCCGACACCCGCCAACACCC

GCTGACGCGCCCTGACGGGCTTGTCTGCTCCCGGCATCCGCTTACAGACAAGCTGTGACC

GTCTCCGGGAGCTGCATGTGTCAGAGGTTTTCACCGTCATCACCGAAACGCGCGAGGCAG

CTGCGGTAAAGCTCATCAGCGTGGTCGTGAAGCGATTCACAGATGTCTGCCTGTTCATCCG

CGTCCAGCTCGTTGAGTTTCTCCAGAAGCGTTAATGTCTGGCTTCTGATAAAGCGGGCCAT

GTTAAGGGCGGTTTTTTCCTGTTTGGTCACTGATGCCTCCGTGTAAGGGGGATTTCTGTTCA

TGGGGGTAATGATACCGATGAAACGAGAGAGGATGCTCACGATACGGGTTACTGATGATGA

ACATGCCCGGTTACTGGAACGTTGTGAGGGTAAACAACTGGCGGTATGGATGCGGCGGGA

CCAGAGAAAAATCACTCAGGGTCAATGCCAGCGCTTCGTTAATACAGATGTAGGTGTTCCAC

AGGGTAGCCAGCAGCATCCTGCGATGCAGATCCGGAACATAATGGTGCAGGGCGCTGACT

TCCGCGTTTCCAGACTTTACGAAACACGGAAACCGAAGACCATTCATGTTGTTGCTCAGGT

CGCAGACGTTTTGCAGCAGCAGTCGCTTCACGTTCGCTCGCGTATCGGTGATTCATTCTGC

TAACCAGTAAGGCAACCCCGCCAGCCTAGCCGGGTCCTCAACGACAGGAGCACGATCATG

CGCACCCGTGGGGCCGCCATGCCGGCGATAATGGCCTGCTTCTCGCCGAAACGTTTGGTG

GCGGGACCAGTGACGAAGGCTTGAGCGAGGGCGTGCAAGATTCCGAATACCGCAAGCGA

CAGGCCGATCATCGTCGCGCTCCAGCGAAAGCGGTCCTCGCCGAAAATGACCCAGAGCGC

TGCCGGCACCTGTCCTACGAGTTGCATGATAAAGAAGACAGTCATAAGTGCGGCGACGATA

GTCATGCCCCGCGCCCACCGGAAGGAGCTGACTGGGTTGAAGGCTCTCAAGGGCATCGG

TCGAGATCCCGGTGCCTAATGAGTGAGCTAACTTACATTAATTGCGTTGCGCTCACTGCCCG

CTTTCCAGTCGGGAAACCTGTCGTGCCAGCTGCATTAATGAATCGGCCAACGCGCGGGGA

GAGGCGGTTTGCGTATTGGGCGCCAGGGTGGTTTTTCTTTTCACCAGTGAGACGGGCAAC

AGCTGATTGCCCTTCACCGCCTGGCCCTGAGAGAGTTGCAGCAAGCGGTCCACGCTGGTT

TGCCCCAGCAGGCGAAAATCCTGTTTGATGGTGGTTAACGGCGGGATATAACATGAGCTGT

CTTCGGTATCGTCGTATCCCACTACCGAGATATCCGCACCAACGCGCAGCCCGGACTCGGT

AATGGCGCGCATTGCGCCCAGCGCCATCTGATCGTTGGCAACCAGCATCGCAGTGGGAAC

GATGCCCTCATTCAGCATTTGCATGGTTTGTTGAAAACCGGACATGGCACTCCAGTCGCCTT

CCCGTTCCGCTATCGGCTGAATTTGATTGCGAGTGAGATATTTATGCCAGCCAGCCAGACGC

AGACGCGCCGAGACAGAACTTAATGGGCCCGCTAACAGCGCGATTTGCTGGTGACCCAAT

GCGACCAGATGCTCCACGCCCAGTCGCGTACCGTCTTCATGGGAGAAAATAATACTGTTGA
TGGGTGTCTGGTCAGAGACATCAAGAAATAACGCCGGAACATTAGTGCAGGCAGCTTCCAC
AGCAATGGCATCCTGGTCATCCAGCGGATAGTTAATGATCAGCCCACTGACGCGTTGCGCG
AGAAGATTGTGCACCGCCGCTTTACAGGCTTCGACGCCGCTTCGTTCTACCATCGACACCA
CCACGCTGGCACCCAGTTGATCGGCGCGAGATTTAATCGCCGCGACAATTTGCGACGGCG
CGTGCAGGGCCAGACTGGAGGTGGCAACGCCAATCAGCAACGACTGTTTGCCCGCCAGTT
GTTGTGCCACGCGGTTGGGAATGTAATTCAGCTCCGCCATCGCCGCTTCCACTTTTTCCCG
CGTTTTCGCAGAAACGTGGCTGGCCTGGTTCACCACGCGGGAAACGGTCTGATAAGAGAC
ACCGGCATACTCTGCGACATCGTATAACGTTACTGGTTTCACATTCACCACCCTGAATTGACT
CTCTTCCGGGCGCTATCATGCCATACCGCGAAAGGTTTTGCGCCATTCGATGGTGTCCGGG
ATCTCGACGCTCTCCCTTATGCGACTCCTGCATTAGGAAGCAGCCCAGTAGTAGGTTGAGG
CCGTTGAGCACCGCCGCCGCAAGGAATGGTGCATGCAAGGAGATGGCGCCCAACAGTCC
CCCGGCCACGGGGCCTGCCACCATACCCACGCCGAAACAAGCGCTCATGAGCCCGAAGT
GGCGAGCCCGATCTTCCCCATCGGTGATGTCGGCGATATAGGCGCCAGCAACCGCACCTG
TGGCGCCGGTGATGCCGGCCACGATGCGTCCGGCGTAGAGGATCGAGATCTCGATCCCGC
GAAATTAATACGACTCACTATAGGGGAATTGTGAGCGGATAACAATTCCCCTCTAGGATCC

#### 2. Quantitative analysis pipeline

Quantitative Vesicle Analysis (v7.0.8) [1] quantifies fluorescence in confocal images of SUPER templates, synthetic cells, and anti-FLAG agarose beads. Its six steps combine automated segmentation, manual verification, spatially defined fluorescence measurements, plotting, and statistical analysis. Each object remains linked to its source image, replicate, and review history.

##### 2.1 Step 1 – Image organization

The user standardizes image names and selects the channel(s) for segmentation and fluorescence measurement. For images acquired with the Andor iXon EM-CCD camera, the pipeline uses a detector pedestal of 100 raw intensity counts and subtracts this offset where required for intensity ratios.

#### 2.2 Step 2 – Automated image segmentation

Cellpose 4.2.1.1 segments candidate objects in the selected images using cpsam_v2 [2,3]. A flow-consistency filter and a minimum mask area exclude unsuitable predictions before measurement. The segmentation settings are listed in **Table S3**.

#### 2.3 Step 3 – Manual verification of masks

The reviewer checks each mask against the original segmentation image and can remove false detections, add masks for missed objects, or reshape existing masks. The verified masks define the objects used for quantification.

#### 2.4 Step 4 – Fluorescence measurement

##### 2.4.1 Boundary determination and sampling of the membrane and lumen

For synthetic cells and SUPER templates, Cellpose tends to place the mask boundary at the outer edge of the membrane signal. The pipeline locates the membrane fluorescence peak within ±1.20 µm of this boundary to refine the contour. It measures mean membrane intensity across a fixed band extending 0.47 µm on either side of the contour (0.94 µm total). An additional 0.47 µm inner gap limits membrane spillover by restricting synthetic cell lumen measurements to pixels more than 0.94 µm inside the contour. Exterior sampling begins 0.94 µm outside the contour and spans 1.17 µm, ending at 2.11 µm. A 0.70 µm clearance excludes neighboring objects. Distances are converted to pixels using the confocal microscope calibration (0.23 µm per pixel at 60×

magnification). SUPER templates have solid cores, so lumen-based measurements are unavailable.

For anti-FLAG agarose beads, the verified differential interference contrast (DIC) outline defines a fixed surface band extending 1.20 µm inward and 1.40 µm outward. Bead surface fluorescence is averaged across this band. A 0.70 µm gap separates its outer edge from the 2.50 µm-wide background annulus (2.10–4.60 µm outside the outline).

##### 2.4.2 Local background determination

The median intensity in the exterior annulus (B) defines the local baseline. When aggregate exclusion is enabled, the pipeline detects bright connected regions against a robust spatial background estimate using an $8\sigma$ seed threshold, a $4\sigma$ growth threshold, a minimum area of 1 $µm^2$, and a 0.35 µm exclusion margin. To find background beyond the halo that spinning-disk confocal imaging can produce as an artifact around very bright SUPER templates, the pipeline searches outward up to 4 µm in 12 angular sectors for three consecutive intervals with background-like intensities. Quantification uses the original fluorescence values.

##### 2.4.3 Drift correction

For each field and channel, the pipeline estimates one translation from the structural image to the fluorescence image. It combines cross-correlation estimates from patches around object edges and uses consensus ring fits for bead alignment. Estimates must agree across spatially distributed objects and fall within the 2 µm shift limit. The pipeline maps sampling regions onto the native fluorescence grid and flags uncertain placement for Step 5.

##### 2.4.4 Primary fluorescence measurements

We report three specimen-specific ratios. $M$, $S$, and $L$ denote mean intensities in the membrane band, bead surface band, and lumen, respectively. $B$ is the median intensity in the local exterior annulus, and $\delta$ is the camera offset of 100 raw counts. These optical-section intensity ratios are uncalibrated with respect to molecular surface density. The bands can include fluorescence from soluble material within the optical response.

###### 2.4.4.1 Membrane enrichment ratio for synthetic cells

The membrane enrichment ratio compares mean membrane ($M$) and lumen ($L$) intensities after subtracting the local exterior baseline ($B$) from each.

$$\text{Membrane enrichment ratio} = \frac{M - B}{L - B}$$

###### 2.4.4.2 Normalized membrane fluorescence for SUPER templates

The pipeline’s Membrane-to-Outside Ratio normalizes mean membrane band fluorescence to the median intensity of the surrounding solution after subtracting the camera offset ($\delta$) from both values.

$$\text{Membrane-to-outside ratio} = \frac{M - \delta}{B - \delta}$$

###### 2.4.4.3 Normalized lumen fluorescence for synthetic cells

The pipeline’s Lumen-to-Outside Ratio normalizes mean lumen fluorescence to the median intensity of the surrounding solution after subtracting the camera offset ($\delta$) from both values.

$$\text{Membrane-to-outside ratio} = \frac{L - \delta}{B - \delta}$$

###### 2.4.4.4 Normalized surface fluorescence for anti-FLAG beads

The pipeline’s Surface-to-Outside Ratio normalizes mean bead surface band fluorescence ($S$) to the median intensity of the surrounding solution ($B$) after subtracting the camera offset from both values.

$$\text{Surface-to-outside ratio} = \frac{S - \delta}{B - \delta}$$

##### 2.4.5 Other exported measurements

The pipeline exports additional measurements for inspection in Step 5. We did not use them in this study. Morphological measurements include area, centroid, equivalent diameter, Crofton perimeter, circularity, axis lengths, aspect ratio, eccentricity, and solidity. Fluorescence outputs include means and medians for the membrane, lumen, exterior, and whole mask, standard deviations (SDs) where applicable, membrane and lumen 10th and 90th percentiles, and raw and background-subtracted integrals. Derived measurements include lumen-to-membrane ratios, $\log_2$ transforms of positive ratios, excess signal and contrast-to-noise for the membrane and lumen, and normalized lumen dispersion (coefficient of variation, p90−p10, and p95−p5). Each row includes registration, saturation, background, halo, and ring-capture diagnostics.

##### 2.4.6 Quality control rules

Quality control (QC) applies separately to each metric. A failed measurement is recorded as unavailable and never assigned a value of zero. The following checks guard against contamination (such as lipid aggregates near synthetic cells), incomplete sampling, and numerical instability (for example, a near-zero denominator) in band-based measurements.

The pipeline flags candidate synthetic cells and SUPER templates with disconnected masks, unavailable morphology measurements, circularity ($4\pi \times \text{area/perimeter}^2$) $< 0.70$, or aspect ratio $> 2.0$. It excludes synthetic cells with equivalent diameters below 5 μm. For SUPER templates, objects below 4 μm are excluded because the silica beads are 5 μm in diameter and objects below the cutoff are most likely lipid aggregates. By default, synthetic cells and SUPER templates are excluded if the original or aligned mask touches the image border, where the contour may be incomplete. The same border check flags anti-FLAG beads for an inclusion decision by the reviewer in Step 5.

To ensure a reliable membrane fluorescence profile across most of the perimeter, contour refinement requires at least 8 supported points, a usable membrane peak at ≥ 60% of sampled points, and no unsupported arc longer than 25% of the perimeter. The pipeline flags weak or ambiguous edges, invalid or overlapping contours, and unverified alignment to prevent sampling errors at the membrane or bead surface.

For reliable mean intensities in synthetic cells, SUPER templates, and anti-FLAG beads, each membrane, exterior, and applicable lumen region must contain at least 20 pixels. At least 70% of the exterior area must be usable (unobstructed by neighboring vesicles or lipid aggregates), and at least 80% of the membrane region must contain usable pixels. To detect contamination and detector limitations, the pipeline flags membrane contact with aggregates, insufficient background pixels, unresolved SUPER template halos with insufficient usable membrane contour, and any saturated pixels in a compartment or the exterior. It also flags unavailable saturation assessments or local baselines. These checks limit brightness bias and identify invalid baselines.

The pipeline reports membrane enrichment for a synthetic cell only when $(L - B)/\sigma \geq 3$, meaning that the lumen signal above background is at least three times the estimated background noise. The noise estimate, $\sigma$, is 1.48 times the median absolute deviation of local exterior pixel intensities, which limits the influence of outliers. If this estimate is zero or unavailable, the pipeline uses background pixels elsewhere in the same image to estimate noise. Below the threshold, the ratio is unavailable because a near-zero or noise-dominated denominator would make it unstable.

#### 2.5 Step 5 – Manual review of measurements

The reviewer inspects compartment overlays, fluorescence images, background and aggregate exclusions, QC flags, and channel alignment. They can adjust the registration shift for a field, edit individual object outlines or exclusion regions, and explicitly include or exclude objects. These changes are intended only when conservative QC rules exclude acceptable synthetic cells, SUPER templates, or anti-FLAG beads. After all samples have been reviewed, the changes to geometry or placement are saved and published, which triggers a full remeasurement of each sample, followed by application of review decisions and updated QC. Publishing only inclusion or exclusion decisions reuses the measured intensities and updates eligibility. Inclusion overrides cannot restore missing or mathematically undefined values. The pipeline preserves the original run and the provenance of published results. Each eligible object counts once per field, channel, and readout. The denominator for each readout omits excluded objects, unavailable values, and entries with invalid metadata or pending remeasurement.

#### 2.6 Step 6 – Plotting and statistical analysis

For plotting, bar graphs that plot the mean values of each independent experiment replicate are created, called “Mean bars” in the pipeline. This plot pools eligible object values across fields within each condition and biological replicate, then calculates one arithmetic mean per replicate. Each bar shows the unweighted arithmetic mean of the replicate means. Overlaid symbols identify the contributing replicates and show their means. Error bars show the sample SD of those means. $N$ denotes the total number of contributing objects, and $n$ denotes the number of biological replicates. The pipeline also exports per-replicate object counts. Optional CSV files following a specified template can be imported to plot bulk measurement data from plate reader assays using the same style and format as the “Mean bars” plot.

SuperPlots show individual object measurements alongside replicate means to distinguish within-experiment heterogeneity from between-experiment variation [4]. Threshold plots show the percentage of sample values above or below a specified threshold, with one bar per condition. This study presents only mean bar graphs. The pipeline exports each plot in vector and PNG formats, along with its key statistics.

We used two-sided paired t-tests (SciPy stats.ttest_rel), matching the same experimental preparation across the conditions or time points compared. The test requires at least two pairs and an estimable, nonzero variance of the paired differences. It assumes independent experimental pairs and approximately normally distributed paired differences. Each preparation is an independent replicate. Individual objects contribute to its mean. Holm’s step-down adjustment controls the familywise error rate across the comparisons selected for each analysis [5]. The pipeline exports the number and identities of pairs, the mean paired difference and its unadjusted 95% confidence interval, and raw and adjusted P values.

#### 2.7 Pipeline implementation

The workflow is implemented in Python. NumPy [6] provides arrays, descriptive statistics and linear algebra. SciPy [7] provides ndimage.distance_transform_edt for sampling distances, label for connected components, gaussian_filter for smoothing, and map_coordinates for interpolation. The pipeline also uses SciPy’s spatial.cKDTree for contour distances, interpolate.RegularGridInterpolator for background interpolation, optimize.least_squares for ring fitting, stats.gaussian_kde for density estimation, stats.ttest_rel for paired tests, and stats.t.ppf for confidence intervals. Scikit-image [8] supplies measure.regionprops, perimeter_crofton, find_contours and feature.match_template. Matplotlib [9] draws bars (Axes.bar), replicate symbols (scatter), error bars (errorbar) and vector exports. Cellpose uses PyTorch. Tifffile, imageio, and Pillow handle image input, output, and display. PyQt6 provides the interface, and OpenCV drawing functions support mask editing. Python’s standard-library CSV and JSON tools, pathlib, and hashlib support tabular output, settings, and provenance tracking. The application code constructs compartments, applies QC, propagates review decisions, aggregates measurements by replicate, and implements Holm’s adjustment. Codex assisted with writing the code, all of which was checked and tested before use in data analysis.
